# A lumbar spine-inspired multibody framework for sequential motion and passive dynamic stability: the stability-spot and buckling hypotheses

**DOI:** 10.64898/2026.12.08.772351

**Authors:** Mehdi Nematimoez, Alexander Breen, Alan Breen

## Abstract

A passive dynamic stability mechanism is proposed for lumbar spine multibody systems based on sequential motion and torque transmission at specific time points “spot”. Within this framework, adjacent bodies interact through action-reaction torque transmission, while the dominant movement body generates the primary torque that initiates sequential motion. Using generalized kinematic interactions, interbody torques are classified into three functional groups: dominant movement, non-dominant movement, and stabilizer segments. Stabilizer segments develop opposing torques that resist local motion, allowing coordinated propagation of movement while maintaining the kinematic integrity of adjacent joints. The framework assumes that synchronized peak angular velocities across all segments could disrupt sequential coordination and may increase susceptibility to buckling through perturbation-like changes in system motion. Although demonstrated using the human spine, the mechanism is formulated as a constrained multibody concept applicable to articulated serial systems. The proposed framework integrates sequential coordination with passive torque transmission, providing a theoretical basis for analyzing stability in multibody chains. It may inform future investigations of robotic manipulators, humanoid robots, exoskeletons, and other articulated mechanisms exhibiting coordinated sequential motion under dynamic loading conditions. However, future research should provide independent mechanical justification for the underlying hypotheses, including the following: the definition and quantification of stability and its index; the conditions associated with buckling; the propagation of forces and torques through a linked system; bodies’ net torque; angular changes and their relevant time intervals; and the contribution of the center of mass to stability and buckling.

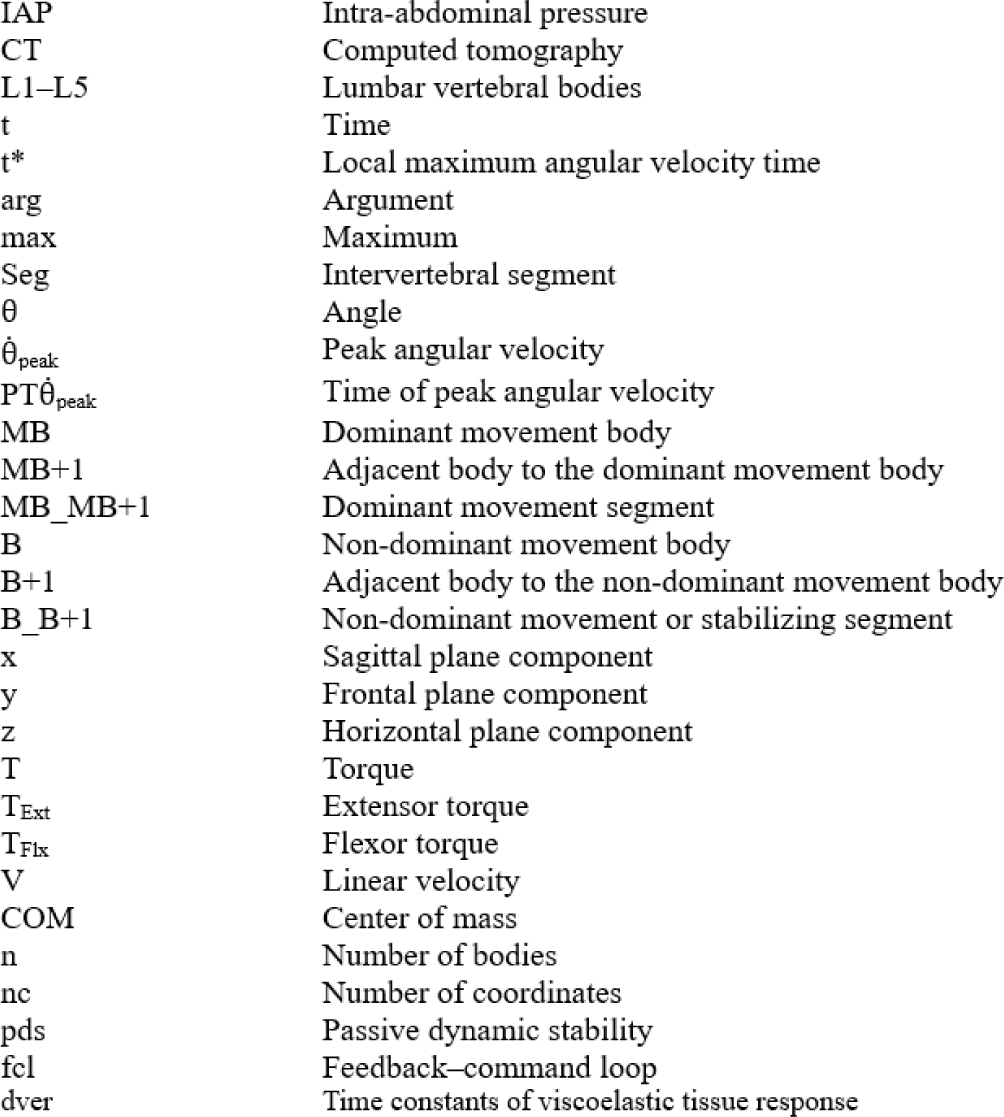

|  |  |
|---|---|
| IAP | Intra-abdominal pressure |
| CT | Computed tomography |
| L1–L5 | Lumbar vertebral bodies |
| t | Time |
| t* | Local maximum angular velocity time |
| arg | Argument |
| max | Maximum |
| Seg | Intervertebral segment |
| θ | Angle |
| θ̇<sub>peak</sub> | Peak angular velocity |
| PTθ̇<sub>peak</sub> | Time of peak angular velocity |
| MB | Dominant movement body |
| MB+1 | Adjacent body to the dominant movement body |
| MB_MB+1 | Dominant movement segment |
| B | Non-dominant movement body |
| B+1 | Adjacent body to the non-dominant movement body |
| B_B+1 | Non-dominant movement or stabilizing segment |
| x | Sagittal plane component |
| y | Frontal plane component |
| z | Horizontal plane component |
| T | Torque |
| T<sub>Ext</sub> | Extensor torque |
| T<sub>Flx</sub> | Flexor torque |
| V | Linear velocity |
| COM | Center of mass |
| n | Number of bodies |
| nc | Number of coordinates |
| pds | Passive dynamic stability |
| fcl | Feedback–command loop |
| dver | Time constants of viscoelastic tissue response |

## 1 Introduction

In the human body, bones, fibrocartilaginous structures, and surrounding soft tissues collectively form a sophisticated, highly flexible multibody system known as the spine. This system comprises the vertebrae, intervertebral discs, ligaments, and musculature, all of which contribute to spinal stability and mobility. Based on vertebral morphology, anatomical characteristics, and sagittal curvature, the spine is divided into the cervical, thoracic, and lumbar regions, in addition to the relatively rigid sacrum and coccyx [1-3]. Variations in vertebral number, morphology, and spinal curvature have played a fundamental role in human evolution, posture, and locomotion. In particular, the evolutionary transition from six to five lumbar vertebrae, together with the development of lumbar lordosis, is thought to have facilitated habitual bipedalism by increasing the range of sagittal-plane motion while improving resistance to shear loading [4]. In modern humans, the standing spinal configuration enables the diverse postural and movement demands of daily living, occupational tasks, and athletic performance [5]. However, this remarkable mechanical versatility is accompanied by a high susceptibility to injury. Low back pain remains one of the leading causes of disability worldwide, accounting for 832 years living with disability per 100,000 population in 2020, and its global prevalence is projected to increase from approximately 635 million people to 800 million by 2050 [6, 7].

To understand spinal function, vulnerability to injury, pathological conditions, and associated clinical challenges, it is first necessary to understand the mechanisms that govern both static and dynamic spinal stability. Historically, the concept of spinal stability has emerged from studies of the standing spine and has been defined as the ability of the spinal system to maintain or return to its equilibrium state following a perturbation, provided that the resulting displacement remains within the physiological range [8]. From a mechanical perspective, the standing spine is a highly statically indeterminate system, meaning that the equations of static equilibrium alone are insufficient to uniquely determine the internal forces. This indeterminacy arises because the number of muscles, when modelled as force-generating elements (or passive strings in a simplified mechanical representation), greatly exceeds the minimum number required to satisfy equilibrium conditions [9]. The problem becomes considerably more complex under dynamic conditions, particularly during sequential flexion and extension movements. Consequently, several mechanisms have been proposed to explain dynamic spinal stability, including ‘muscle co-contraction’ [10], the ‘hydraulic amplifier’ mechanism [11], ‘intra-abdominal pressure’ (IAP) [12], and the ‘compressive follower load’ concept [13]. Although each mechanism has contributed valuable insights, none fully explains the dynamic stabilization of the spine during physiological movement, and the underlying mechanical principles remain incompletely understood.

The spinal musculature plays a fundamental role in maintaining spinal stability. In the absence of active muscular support, the spine can withstand a compressive load of less than approximately 90 N before buckling [14]. To illustrate this stabilizing function, the musculature has been likened to the rigging of a ship’s mast, where tensioned cables increase the stiffness of the multibody structure and enhance its resistance to buckling [15]. Accordingly, muscle co-contraction has been proposed as a primary mechanism for increasing spinal stiffness and stability. However, experimental and modelling studies suggest that co-contraction is most effective under relatively low trunk torques, such as during upright standing, whereas its contribution appears to diminish under high-torque tasks, including heavy lifting [10]. Nevertheless, abdominal muscle co-contraction has also been shown to improve stability during the lifting of unstable loads, highlighting the context-dependent role of muscular activation in spinal stabilization [16].

A proposed stabilization mechanism is based on the anatomical integration of the abdominal muscles, back muscles, and the thoracolumbar fascia. This concept assumes that the thoracolumbar fascia, despite lacking contractile elements, functions as a passive load-transmitting structure whose tension is generated through the contraction of the surrounding musculature via their anatomical attachments and fascial expansions. Two complementary mechanisms have been proposed. The first, referred to as the abdominal mechanism, suggests that tension within the posterior layer of the thoracolumbar fascia can convert laterally applied forces generated by the abdominal muscles into an extensor torque, thereby resisting trunk flexion [17]. The second, known as the hydraulic amplifier mechanism, proposes that because the fascial fibers are oriented obliquely toward the lumbar spinous processes, increased fascial tension generated by the back muscles resists separation of the spinous processes and consequently opposes lumbar flexion [11]. Despite the biomechanical plausibility of these mechanisms, their quantitative contribution to spinal stability remains uncertain. In particular, detailed anatomical analyses have suggested that the abdominal mechanism contributes only approximately 4–6 Nm of additional extensor torque, which is negligible compared with the estimated maximum extensor torque generated by the back muscles (approximately 250–280 Nm) [17].

Another proposed mechanism of spinal stabilization involves IAP. Biomechanically, an increase in IAP generates hydrostatic forces within the abdominal cavity that are transmitted inferiorly to the pelvic floor and superiorly to the diaphragm. These forces have been hypothesized to produce an extensor torque about the lumbar spine while reducing spinal compressive loading, thereby enhancing spinal stability [12]. However, direct experimental evidence supporting this load-relieving mechanism remains limited. An alternative explanation proposes that spinal stabilization arises from the combined effects of elevated IAP and coordinated trunk muscle activation, which together increase spinal stiffness. Consistent with this hypothesis, an animal study demonstrated that increases in IAP, together with contraction of the diaphragm and transversus abdominis, enhanced intervertebral stiffness [18]. Nevertheless, this mechanism appears to be most relevant during tasks requiring substantial trunk extensor torques, such as lifting or jumping, rather than during low-load or routine movements.

From the perspective of load transmission, the compressive follower load has also been proposed as a mechanism for spinal stability. Introduced by Patwardhan et al. (1999), this concept suggests that lumbar stability in the lordotic posture is enhanced when a compressive force is applied along a path that remains close to the instantaneous centres of rotation of the vertebral segments, thereby "following" the natural curvature of the spine [13]. The original in vitro study evaluated this mechanism under static conditions, including the neutral lordotic posture and trunk flexion of 15° and 25° relative to neutral. Subsequent in vitro experiments showed that the application of a follower load has little influence on intervertebral motion in the sagittal and frontal planes and produces only a slight reduction in axial rotation [19]. The follower load concept has also been widely incorporated into finite element models to investigate spinal biomechanics and estimate physiologically relevant loading conditions. However, most of these studies applied the follower load as a prescribed boundary condition without incorporating experimentally measured spinal kinematics [20].

Multibody mechanics has growing applications in robotics and exoskeletal engineering [21], where understanding the mechanical basis is critical to good design and evaluation. There are several approaches for achieving this purpose in the literature. For example, a study demonstrated that multibody robot movement could be optimized through Newton-type algorithms that are also applicable to human multibody systems [22]. Additionally, various methods have been developed to address stability constraints and control strategies in multibody manipulators by monitoring forces, positions, flexibility, and elastic vibrations, depending on whether the systems are rigid, flexible, or hybrid. These systems can be controlled using strategies such as computed torque control, vibration damping, impedance control, and adaptive fuzzy logic [23]. However, controlling multibody robots remains challenging when transitioning from rigid to soft robotic systems incorporating elastic elements [24, 25], as these elements introduce more complex interactions and coupling between bodies [26]. This challenge becomes particularly relevant in the development of spine-inspired robotic systems intended for use as exoskeletons, which must adapt to individual users’ postures and musculoskeletal characteristics [27]. Existing feedback control strategies largely rely on biomechanical measurements [28] which are subject to limitations such as soft tissue artefacts [29], signal drift, and magnetic field interference [30] as well as the complexities associated with multilayer muscle-signal interfaces [31, 32]. Furthermore, these approaches do not provide a clear mechanical distinction between active and passive interactions among bodies, making system adjustment and control more complicated.

Although the mechanisms described above have substantially advanced the understanding of spinal stability, they do not preclude the existence of additional stabilizing mechanisms. This is particularly relevant under dynamic conditions, where spinal stability arises from complex interactions among the vertebral bodies, intervertebral joints, and surrounding tissues during movement. A comprehensive understanding of these dynamic interactions remains incomplete, leaving opportunities to investigate complementary or previously unrecognized stabilization mechanisms.

Accordingly, this article proposes a novel passive dynamic intervertebral stability mechanism for the lumbar spine. Although the mechanism is introduced using the lumbar spine as an illustrative example, the underlying concept is applicable to the entire spinal column and, more generally, to flexible spine-like multibody systems.

The remainder of this article is organized as follows. Section 2 provides a brief overview of spinal joint anatomy and physiology. Section 3 describes and formalizes the temporal movement pattern underlying sequential multibody motion. Section 4 introduces and formulates the proposed passive dynamic stability mechanism, followed by a simulation study in Section 5. Sections 6 and 7 present the mechanical concept and mathematical formulation of the proposed mechanism, respectively. Section 8 extends the formulation to lumbar flexion under integrated whole-body movement conditions. Section 9 discusses the scientific basis and biomechanical implications of the proposed mechanism. Section 10 highlights limitations and future study recommendations, and Section 11 concludes the article. Detailed step-by-step analyses of the passive dynamic stability during lumbar spine flexion and during the early phase of the return movement are presented in Supplementary Sections S1 and S2, respectively.

## 2 Spine joints

The human spine consists of 33 vertebrae. Except for the first two cervical vertebrae (the atlas and axis) and the fused sacral and coccygeal vertebrae, adjacent vertebrae are connected through two types of joints: the intervertebral symphyses and the paired facet (zygapophyseal) synovial joints. Mechanical interactions between adjacent vertebral bodies are mediated through these joints, each of which has distinct structural and functional characteristics. The intervertebral symphysis comprises the intervertebral disc and the cartilaginous vertebral endplates. Because the opposing vertebral endplates are separated by the fibrocartilaginous intervertebral disc, loads are transmitted and redistributed through deformation of the disc, which exhibits characteristic viscoelastic behavior [33]. During flexion and extension, angular motion of adjacent vertebrae alters the height and geometry of the intervertebral disc, typically reducing the anterior disc height during flexion while producing coupled sagittal translation [34]. Consequently, vertebral rotation generates region-specific mechanical responses within the intervertebral disc, resulting in non-uniform loading across its structure [35].

The facet joints are true synovial joints covered with hyaline cartilage and enclosed by a fibrous capsule reinforced by surrounding ligaments. In addition to guiding intervertebral motion, these joints contribute to load transfer and mechanical interaction between adjacent vertebrae. Quantitative anatomical measurements from the third cervical vertebra (C3) to the third lumbar vertebra (L3) have shown progressive increases in facet width, height, interfacet dimensions, sagittal and transverse orientation, and articular surface area [36]. Dynamic imaging studies using dual fluoroscopy [37] and computed tomography (CT) [38] have demonstrated that trunk flexion–extension involves coupled translational and rotational motions of the facet joints. Furthermore, both the interfacet spacing and lumbar intervertebral disc space have been reported to increase during lumbar flexion [39, 40].

## 3 Temporal movement pattern

Understanding how adjacent vertebral bodies (e.g., L1–L5) move relative to one another, or equivalently how the lumbar intervertebral angles (L1–L2, L2–L3, L3–L4, L4–L5, and L5–S1) change over time, is a prerequisite for understanding the proposed passive dynamic stability mechanism. This time-dependent sequence of intervertebral motion, commonly referred to in the literature as the temporal movement pattern, describes the order and timing of motion among adjacent spinal segments during movement [41-45]. Several studies have demonstrated that lumbar flexion follows a sequential pattern, with motion typically propagating from the cranial to the caudal vertebrae (i.e., a top-down pattern) [46]. However, this sequential behavior has not been consistently observed under conditions associated with reduced motor control and diminished muscular contribution, such as recumbent lumbar flexion [47, 48]. Rather than moving simultaneously, the lumbar vertebrae rotate sequentially from L1 to L5 with a measurable temporal delay (or lag) between adjacent segments. Recently, this temporal sequence has been quantified using the first derivative of the intervertebral angular displacement, where the timing of the peak angular velocity (θ̇*_peak_*) is used to characterize the order of segmental motion as follows:

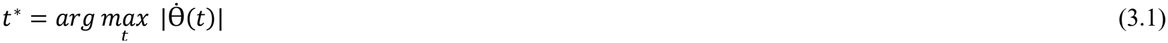

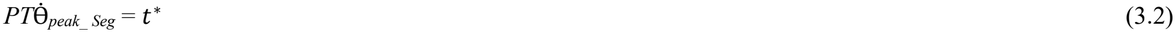

Where *t* represents time*; t\** is defined as the time at which a segment reaches its maximum angular velocity; *arg* denotes the argument; θ̇ represents the first derivative of the intervertebral angle; max indicates the maximum value of θ̇*; PT*θ̇_*peak*_ denotes the peak time of θ̇; Seg is an abbreviation used to identify a motion segment within the system, where each segment consists of two adjacent vertebral bodies and the intervertebral disc between them.

For a top-down temporal movement pattern, the interactions among the lumbar motion segments (L1–S1) are expected to occur in the following sequence:

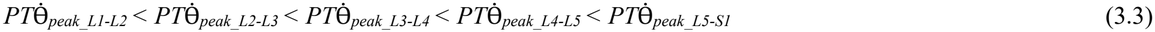

For clarity, throughout this article, body (or bodies) refers to vertebral bodies, whereas segment denotes a spinal motion segment comprising two adjacent vertebral bodies and the intervening joints (i.e., the intervertebral disc and facet joints). According to the top-down temporal movement pattern described by Eq. (3.3), the dominant motion progresses sequentially through the lumbar motion segments in the order L1–L2, L2–L3, L3–L4, L4–L5, and L5–S1. Consequently, during the initial stage of lumbar flexion, the L1–L2 segment is the dominant movement segment, and its constituent vertebral bodies are referred to as the dominant movement bodies (*MB and MB+1: MB_MB+1*). During this phase, the angular velocity of the superior vertebral body is expected to exceed that of the adjacent inferior vertebral body (θ̇*_L1_ >* θ̇*_L2_*). The remaining lumbar motion segments temporarily serve a non-dominant moving and stabilizing role, each comprising two adjacent vertebral bodies (*B and B+1: B_B+1*) until they become the dominant movement segment later in the sequential motion.

## 4 Passive dynamic stability mechanism

The proposed passive dynamic stability mechanism is based on two fundamental principles: the sequential movement pattern of the vertebral bodies and action-reaction torque transmission of motion. During sequential spinal motion, each vertebral body interacts mechanically with its adjacent vertebrae through equal and opposite rotational torques, which may occur as clockwise–counterclockwise (↷↶) or counterclockwise–clockwise (↶↷) torque pairs. The interaction is initiated by the dominant movement body (*MB*), which generates the primary action torque at the time of peak angular velocity (*PT*θ̇*_peak_ Seg_*) in accordance with the sequential movement pattern. Consequently, irrespective of whether the initiating torque originates from muscular activation, gravitational loading, or another external source, identification of the dominant movement body enables the action–reaction torque interactions to be determined sequentially for the adjacent vertebral bodies (*B, B+1, B+2*, …) (Fig. 1).

**Fig. 1.**
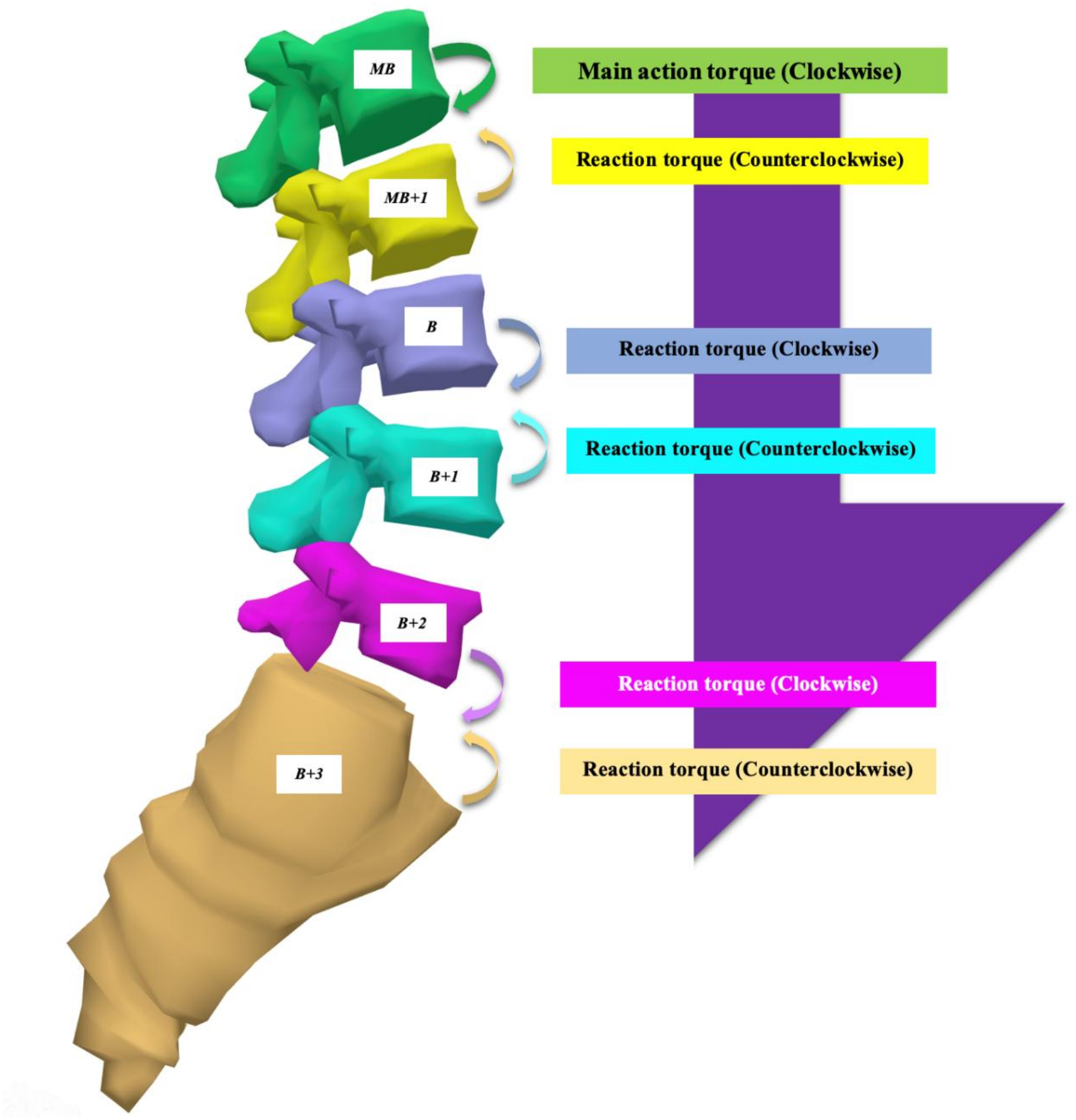
Determination of the reaction torques acting on each vertebral body based on identification of the dominant movement body (MB). The figure illustrates a top-down temporal movement pattern of the lumbar spine, in which the superior vertebral body (MB) is the dominant movement body and generates the primary action torque that initiates the sequential action–reaction torque interactions. Clockwise rotation is defined as negative, and counterclockwise rotation as positive.

In the present study, the term passive does not imply the absence of motor control or muscle activity. Rather, it refers to the generation of stabilizing intervertebral torques that emerge mechanically from sequential interactions among adjacent vertebral bodies after movement has been initiated. Motor control remains responsible for selecting the movement strategy, initiating motion, and maintaining spinal integrity (e.g., through the compressive follower load), whereas the proposed passive mechanism describes the subsequent mechanical interactions among vertebral bodies.

The intervertebral torques generated by the interaction between adjacent vertebral bodies, arising from the action of the dominant movement body (*MB*) and the corresponding reaction of the adjacent vertebral bodies (*MB+1*) (Eqs. 4.1–4.2), define three functional categories of spinal motion segments: (1) the *dominant movement segment*, (2) the *non-dominant movement segment*, and (3) the *stabilizing segment*.

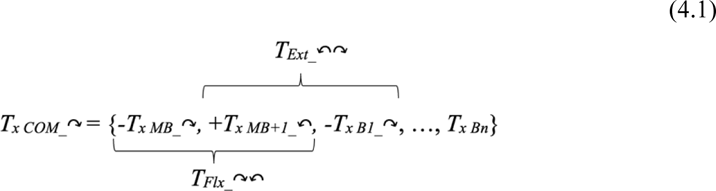

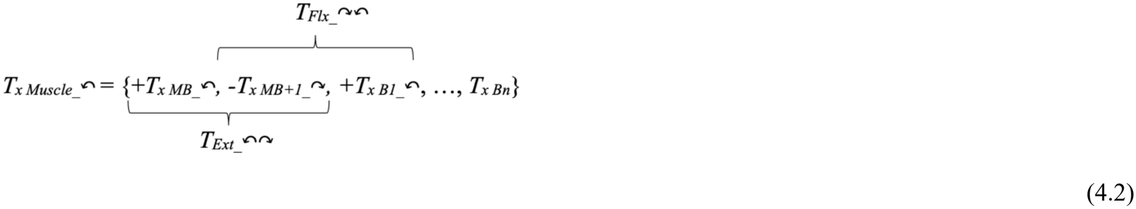

Convention: clockwise rotation is defined as negative, and counterclockwise rotation as positive.

During lumbar flexion, an intervertebral torque producing flexion (↷↶) (Fig. 2a), or during lumbar extension, an intervertebral torque producing extension (↶↷) (Fig. 2b), is classified according to its source. If the torque is generated by the dominant movement body (MB), the corresponding spinal motion segment is defined as the *dominant movement segment*; otherwise, it is classified as a *non-dominant movement segment*.

**Fig. 2.**
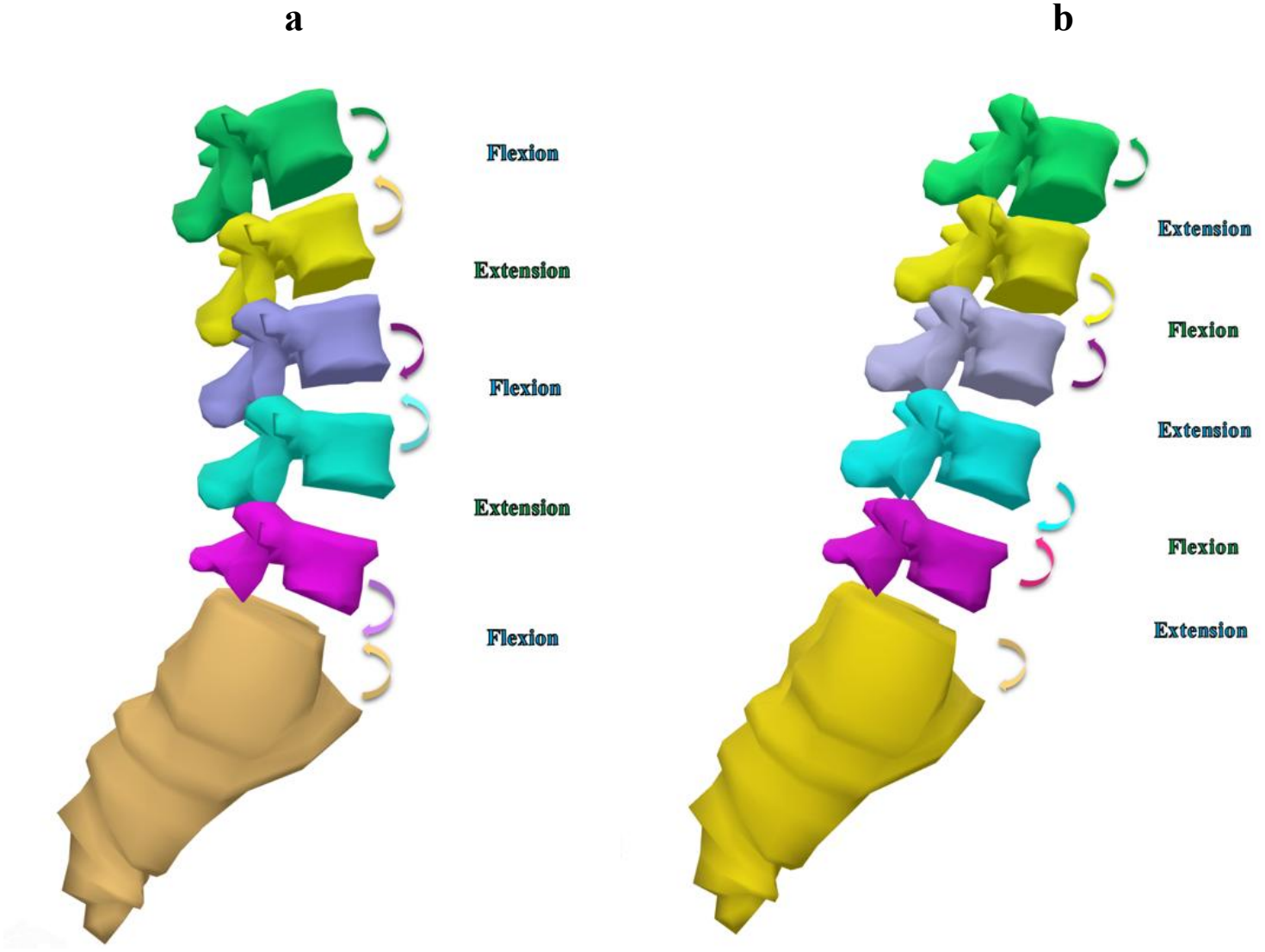
Functional classification of spinal motion segments during sequential lumbar movement. **(a)** During lumbar flexion, when the temporal movement pattern is initially top-down, the uppermost motion segment acts as the dominant movement segment and undergoes flexion (↷↶), whereas some segments generate extensor torques (↶↷) and function as stabilizing segments. **(b)** During lumbar extension (return), when the temporal movement pattern is initially bottom-up, the lowermost motion segment acts as the dominant movement segment and undergoes extension (↶↷), whereas some segments generate flexor torques (↷↶) and function as stabilizing segments. Clockwise rotation is defined as negative, and counterclockwise rotation as positive.

The passive dynamic intervertebral stability mechanism is attributed to the third functional group of intervertebral segments, referred to as *stabilizing segments*. These segments generate extension torques (↶↷) during flexion (↷↶) (Fig. 2a) or flexion torques (↷↶) during extension (↶↷) (Fig. 2b). It is important to note that the intervertebral torques generated by stabilizing segments may either produce an opposing movement or resist the ongoing movement, depending on the interaction conditions among adjacent segments.

From a conservative perspective, if stability is considered only in the case where stabilizing segments maintain approximately unchanged intervertebral angles, the motion of the dominant movement segment can proceed while the remaining segments provide passive resistance against excessive deformation. Accordingly, for the development of the proposed mechanism, it is hypothesised that spinal buckling occurs when all motion segments simultaneously reach their peak angular changes (i.e., the peaks of the first derivatives of their intervertebral angles) (Fig. 3). Under this condition, the coordinated sequential interaction among segments would be lost, resulting in an unexpected increase in the linear velocity of the upper-body centre of mass (COM) in multiple planes.

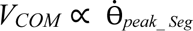

**Fig. 3.**
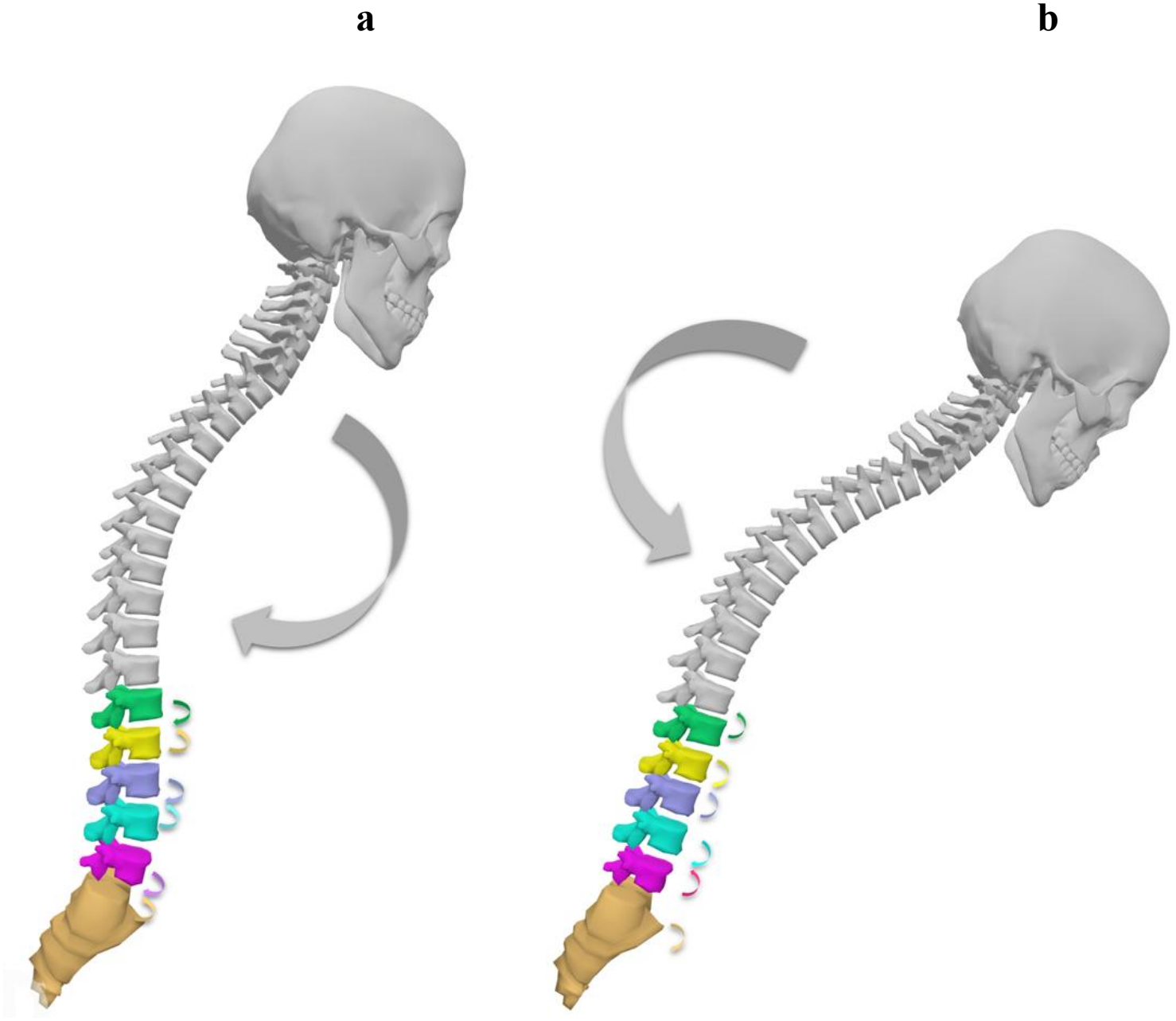
Sources of the initiating torque for the dominant movement body during sequential lumbar motion. (a) During flexion, the torque generated by the thorax center of mass (*T_x COM_*: ↷) acts on the dominant movement body (MB). (b) During extension (return), the initiating torque is produced by muscle contraction (*T_x Muscle_*: ↶) and acts on the dominant movement body. Clockwise rotation is defined as negative, and counterclockwise rotation as positive.

Therefore, the proposed mechanism enables the spine to behave as a flexible multibody system that moves in a sequential, stepwise manner, consistent with the previously described top-down and bottom-up movement patterns. During flexion, the initiating torque is generated by the thorax center of mass (*T_x COM_*: ↷), which drives the dominant movement body (MB). In contrast, during extension (return), the initiating torque is generated primarily through muscle activation (*T_x Muscle_*: ↶). Importantly, neither of these primary torque generators directly applies torque to the stabilizing segment bodies; instead, the stabilizing interactions emerge from the passive torque exchanges among adjacent vertebral bodies. Therefore, the proposed stability mechanism is considered passive (Fig. 3) because they arise from mechanical interactions among vertebral bodies rather than from direct neural control of each stabilizing segment.

Nevertheless, this form of passive stability requires sufficient spinal integrity to maintain the vertebral bodies as an interconnected mechanical system. This requirement is consistent with the concept of the compressive follower load, which maintains contact and alignment among spinal elements and enables effective torque transmission and interaction between adjacent vertebral bodies [13].

The proposed passive mechanism considers only the direction of the intervertebral torques, assuming that their magnitudes are proportional (Eqs. 4.3 and 4.4). This simplification is primarily due to the current challenges associated with accurately measuring intervertebral kinetics experimentally, particularly in the upper spinal segments. Consequently, much of the available kinetic information has been derived from biomechanical models, many of which do not explicitly incorporate the temporal movement patterns of the spine. This limitation is further complicated by the highly variable mechanical behavior of the intervertebral discs, which depends on multiple factors, including loading mode, spinal level, tissue health status, and individual-specific characteristics [49, 50].

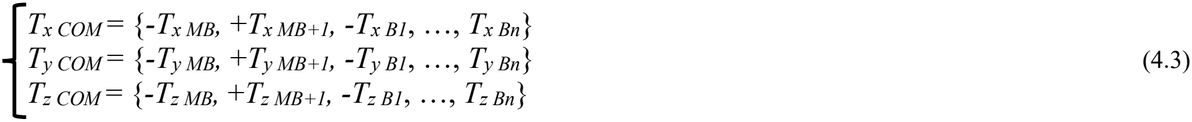

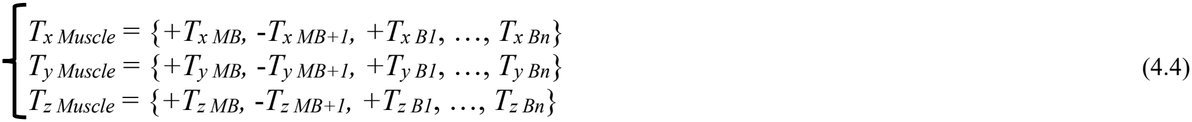

where *T* denotes torque; *x*, *y*, and *z* represent the sagittal, frontal, and horizontal plane components, respectively; *COM* denotes the upper-body center of mass; *MB* is an abbreviation for the dominant movement body; *B* represents the other vertebral bodies involved in the sequential interaction; and *n* indicates the number of bodies involved in the analyzed sequence; clockwise rotation is defined as negative, and counterclockwise rotation as positive.

## 5 Simulation of passive dynamic stability mechanism

This section aims to provide a comprehensive evaluation of the proposed passive dynamic stability mechanism through two objectives: (1) simulating the interaction between dominant movement and stabilizing segments, and (2) comparing sequential top-down and simultaneous movement patterns to provide insight into stability and buckling from the perspective of the proposed mechanism.

To demonstrate the interaction between dominant movement and stabilizing segments, sagittal-plane flexion data were simulated. According to the proposed passive stability concept, when a dominant movement segment reaches the peak of the change in its intervertebral motion angle (i.e., peak angular velocity), a stabilizing segment, whether adjacent to or distant from the dominant segment, generates an opposing extension torque that is assumed to maintain its intervertebral angle. Consequently, this maintained angle should be reflected by the first derivative of the stabilizing segment, with its angular velocity approaching zero.

This interaction is illustrated in Fig. 4, where the local maximum peak of the dominant segment temporally coincides with the local minimum peak of the stabilizing segment. To further clarify this interaction, the dominant and stabilizing segment data were simulated using the following variables and formulations:

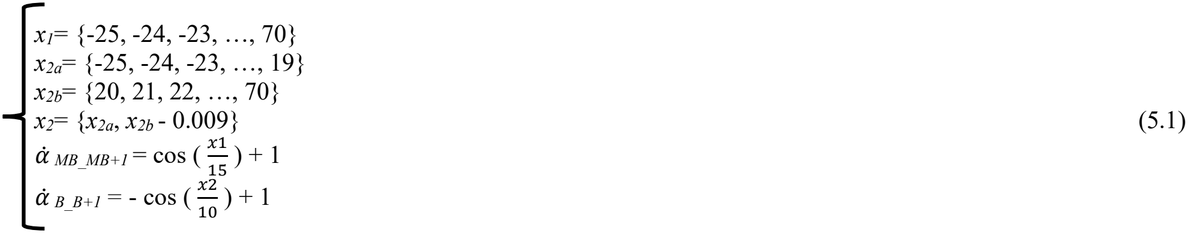

**Fig. 4.**
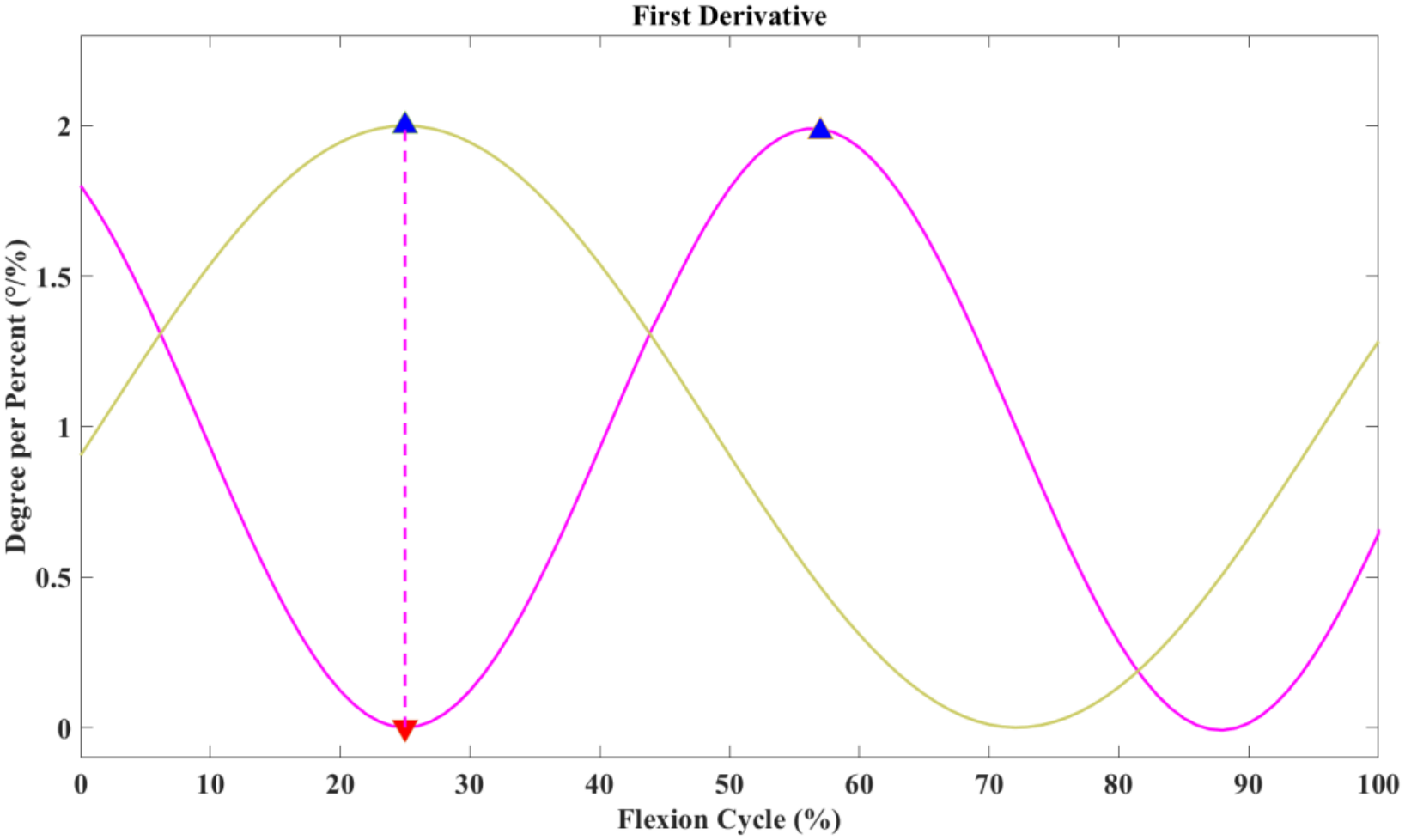
Simulated first derivatives of angular motion illustrating the hypothesised relationship between a dominant movement segment (mustard) and a stabilising segment (magenta). The dominant movement rate reaches its maximum, while the stabilising segment rate reaches its minimum near zero at approximately 25% of the cycle. This simulation illustrates the proposed kinematic hypothesis; the coincidence is determined by the selected mathematical functions and does not independently demonstrate a dynamic interaction, mechanical stabilisation, or maintenance of the intervertebral angle.

Where *x_1_* represents the input data for the dominant movement body (MB; mustard color); *x_2a_* represents the first half of the input data for the stabilizing body; *x_2b_* represents the second half of the input data for the stabilizing body; *x_2_* represents the complete input data for the stabilizing body (magenta color); *α̇ is* denotes the simulated first derivative data; MB is an abbreviation for the dominant movement body; and B denotes the stabilizing body. A small vertical offset (−0.009) was applied to the second portion of the simulated stabilizing-segment profile to introduce a minor difference in the peak magnitude relative to the unadjusted profile. This adjustment was used solely to distinguish the simulated peak values for illustrative purposes and does not represent a physically derived biomechanical parameter.

Considering the spine’s range of motion, mobility, and flexibility, previous biomechanical studies have predominantly focused on sagittal-plane motion, particularly during flexion, as this provides a useful framework for investigating segmental movement patterns and exploring hypotheses related to buckling and stability. Accordingly, Fig. 5 illustrates two temporal movement patterns: top-down sequential and simultaneous. In the top-down sequential pattern, the peaks of the first derivatives of the intervertebral angles occur at different times, progressing sequentially from L1–L2 to L5–S1. In the simultaneous pattern, all intervertebral segments reach their peak angular velocities at the same time. These simulations illustrate alternative patterns of segmental coordination; however, the timing of peak angular velocities alone do not establish whether a segment provides stabilisation or whether the overall movement is mechanically stable. These simulations are intended solely to illustrate differences in the temporal coordination of segmental motion; they are not designed to represent or test the stabilising-segment hypothesis described in Fig.4.

**Fig. 5.**
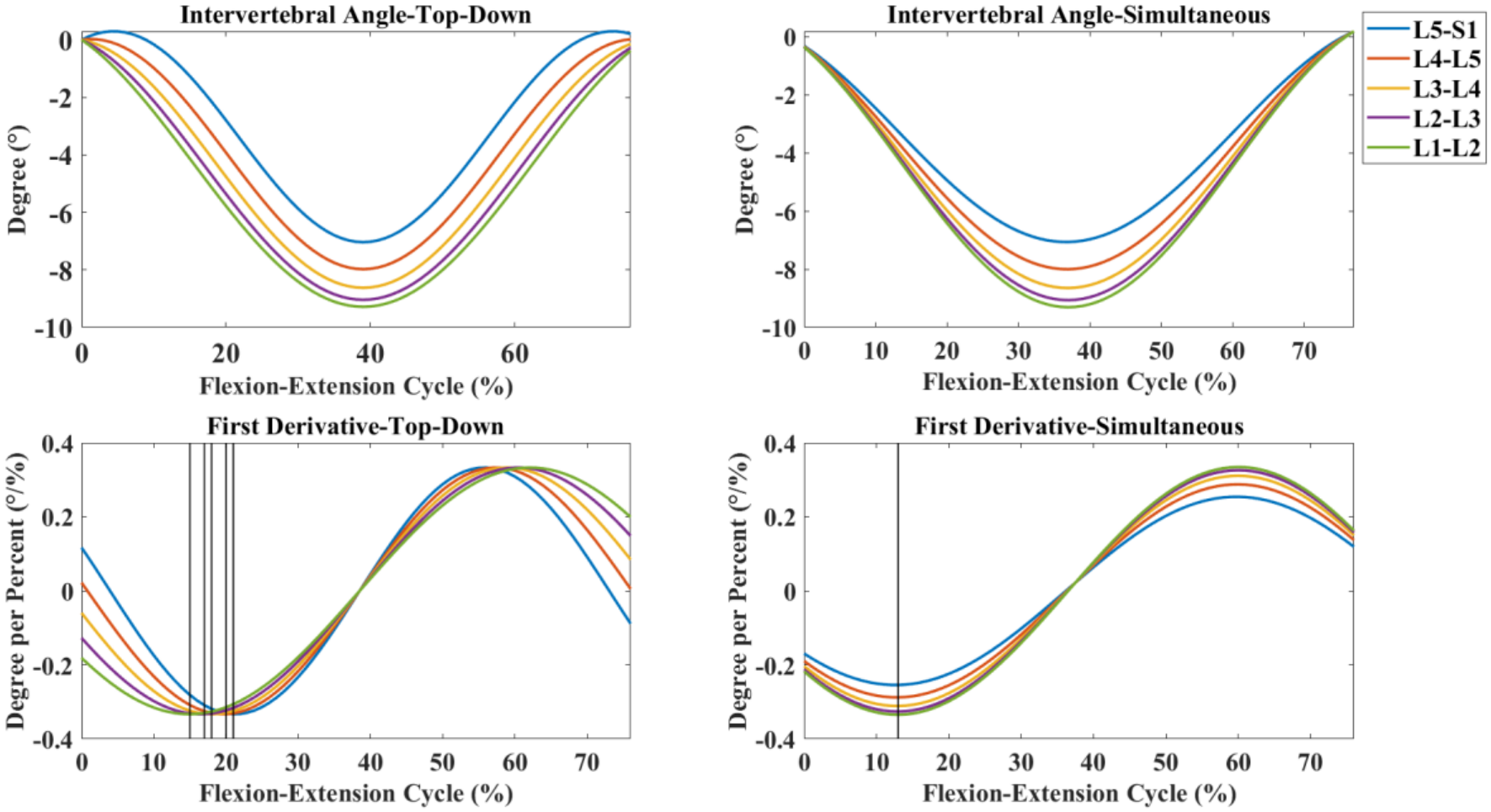
Simulation of lumbar intervertebral angle patterns under two temporal movement conditions: top-down (left column) and simultaneous (right column). The peak times of the first derivatives of the intervertebral angles differ between the two patterns, progressing sequentially from L1–L2 to L5–S1 in the top-down pattern, whereas all segments reach their peaks simultaneously in the simultaneous pattern. The black vertical lines in the second row indicate the peak timing of each segment. Five separate lines are observed for the top-down pattern, corresponding to the five lumbar motion segments, whereas only one line appears in the simultaneous pattern because the peak times of all five segments overlap.

A previously reported method was adopted to maintain constant segmental angles [51]. Accordingly, the simultaneous movement pattern was simulated from the top-down pattern by assigning the temporal profile of the L1–L2 segment to all lumbar segments, as follows:

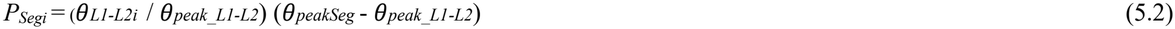

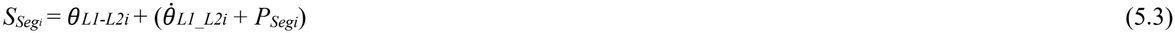

Where *P_Segi_* is the adjustment factor that preserves the spatial peak of each segment while assigning the temporal pattern of the L1–L2 segment; *θ_L1-L2i_* is the angular time series of the L1–L2 segment at data point i, whose temporal pattern is used to simulate the motion of the other segments; *θ_peak_L1-L2_* is the peak angle of the L1–L2 segment; *θ_peakSeg_* is the peak angle of the simulated segment (L2–L3, L3–L4, L4–L5, or L5–S1); *S_Segi_* is the simulated data point for a segment that preserves the temporal pattern and spatial peak of the original data; and *θ̇*_*L1_L2i*_ is the first derivative (angular velocity) of the L1–L2 angular time series at data point i.

In the simultaneous movement simulation, the angular displacement profiles of all lumbar segments are constructed as scaled versions of the L1–L2 reference profile. Accordingly, all segments follow the same temporal pattern and reach their respective angular-velocity peaks simultaneously, while the amplitudes of their angular displacements differ according to the applied scaling factors. This simplified computational construction is intended to illustrate the concept of simultaneous segmental movement rather than to represent a mechanically derived model of lumbar spine motion.

Although experimental studies have reported larger temporal lags between the peaks of the first derivatives of the intervertebral angles, particularly during flexion [46], the present simulated data, despite exhibiting relatively small peak-time differences, support the hypothesis that the simultaneous movement pattern produces a higher linear velocity of the thorax COM than the top-down pattern. To evaluate this hypothesis, the simulated angular trajectories were used as inputs for forward kinematic simulations in a previously developed spinal musculoskeletal model (https://simtk.org/projects/pers_fbm_spine) [52] implemented in OpenSim (SimTK, Stanford, USA) [53]. This approach enabled direct comparison of the thorax COM kinematics between the two movement patterns throughout the flexion task. In the simulations, only the lumbar intervertebral joints were modelled as mobile, whereas the cervical and thoracic spinal segments were assumed to be rigid.

In fact, Fig. 6 shows that the thorax COM is positioned further anteriorly, corresponding to a higher instantaneous linear velocity at specific time points during the simultaneous movement pattern than during the top-down pattern, while the overall range of motion of all segments remains unchanged [51]. Consequently, the simultaneous pattern may increase the risk of spinal buckling. In other words, when all motion segments reach their peak angular velocities simultaneously, the coordinated sequential movement is lost, producing a perturbation-like effect that results in a rapid change in the thorax COM trajectory (Fig. 7; Video S1) [54].

**Fig. 6.**
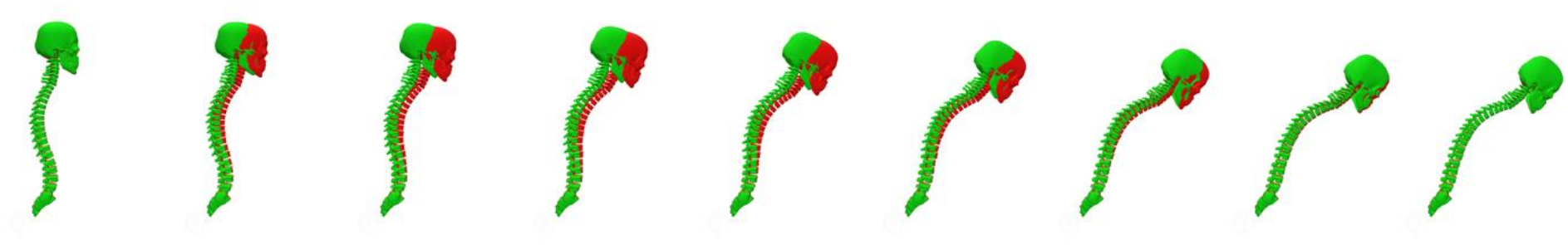
Visual comparison of the top-down sequential (green) and simultaneous (red) lumbar movement patterns from standing (left) to flexion (right), shown at equal time intervals. Hip motion is constrained, and the overall range of motion of the lumbar segments is identical in both simulations. Differences in thorax centre-of-mass (COM) position illustrate the kinematic consequences of the two movement patterns. This simulation is intended to visualise the proposed concepts and does not establish a relationship between COM position or velocity and the risk of spinal buckling.

**Fig. 7.**
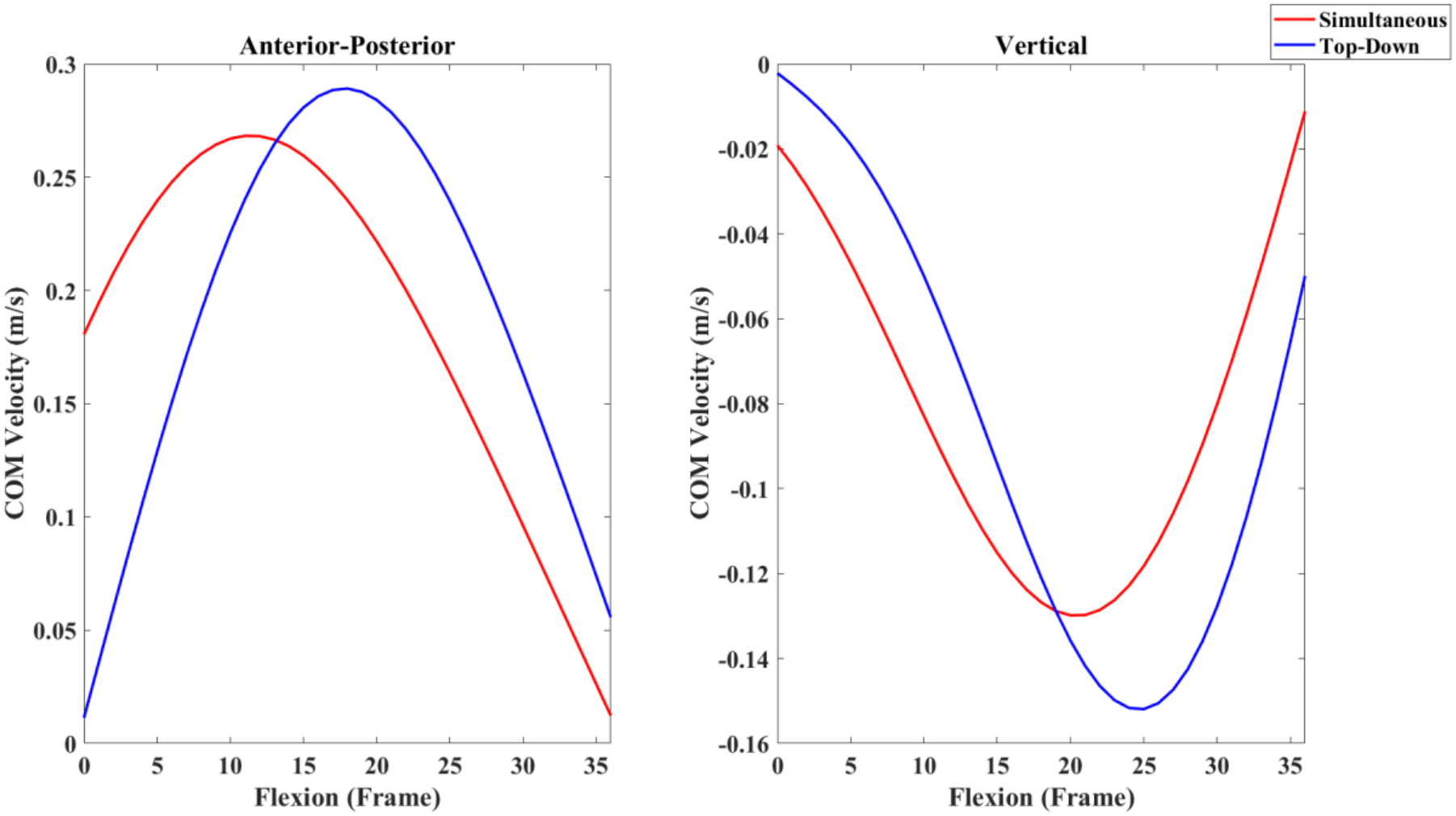
Comparison of the anterior–posterior and vertical velocities of the body COM during the early stage of flexion for the simultaneous (red) and top-down sequential (blue) movement patterns. The overall range of motion of the lumbar segments is identical in both simulations, although the initial COM velocities differ. The simultaneous pattern exhibits higher COM velocities during the early stage of flexion, illustrating a potential kinematic scenario associated with the proposed buckling hypothesis. These differences are intended to visualise the proposed concept and do not independently establish a causal relationship between COM velocity and spinal buckling or demonstrate reduced mechanical stability [42]. The corresponding simulations are presented in Video S1.

The model was designed to simulate a controlled movement condition consistent with the laboratory-based experimental protocol [55]. Hip motion was locked, and the thoracic and cervical spine were modelled as rigid segments to simplify the simulation and isolate lumbar movement patterns. Although the assumptions of locked hip motion and rigid thoracic and cervical regions limit the model’s representation of whole-body movement, they also have broader implications for the application of multibody models.

## 6 Mechanical concept

From a multibody mechanics perspective, the sequential movement of the vertebral bodies can be interpreted using generalized coordinates and kinematic constraint equations [56]. The kinematic state of a multibody system is defined by the position (i.e., *R^i^_x_*, *R^i^_y_*, *and R^i^_z_*) and orientation (*θ^iT^*) of each body. Accordingly, the generalized coordinates

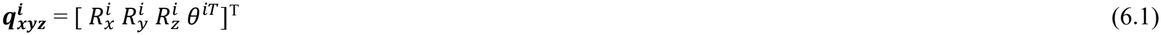

where *R^i^_x_*, *R^i^_y_*, and *R^i^_z_* denotes the global coordinates of the origin of the body-fixed reference frame, and *θ^i^* is the vector of rotational coordinates defining the orientation of the i^th^ vertebral body, from which the corresponding rotation matrix can be formulated.

The generalized coordinates of the entire multibody system are assembled into a single vector, (***q***), comprising the generalized coordinates of all vertebral bodies:

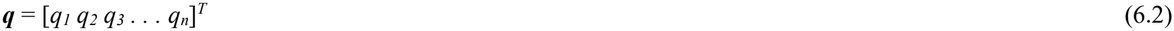

where ***q_i_*** denotes the generalized coordinates of the i^th^ vertebral body, and n is the total number of bodies in the multibody system.

In a multibody system, these n generalized coordinates can be written by nc constraint equations (***φ*** (*q_1_, q_2_, q_3_*, …, *q_n_, t*) = ***φ***(***q****, t*) = 0) as a *holonomic* vector (***φ*** = [***φ*** *_1_*(***q****, t*) ***φ*** *_2_*(***q****, t*) *. . .* ***φ*** *_nc_* (***q****, t*)]*^T^*) that are related, where nc ≤ n.

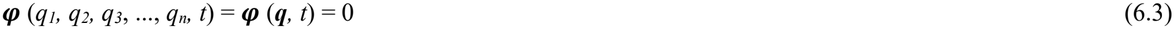

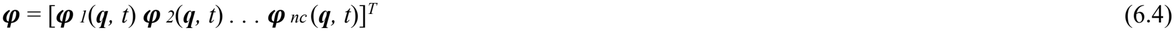

Accordingly, the generalized coordinate system of the spinal multibody model can be represented by separating the cervical (***q****_Cervical_*), thoracic (***q****_Thoracic_*), and lumbar (***q****_Lumbar_*) regions as follows:

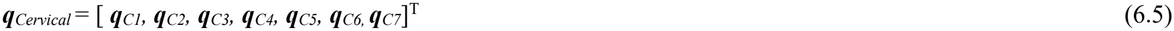

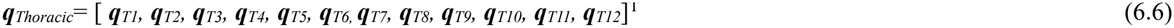

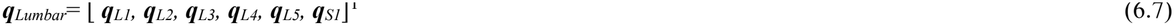

Where C1–C7, T1–T12, and L1–L5 denote the cervical, thoracic, and lumbar vertebral regions, respectively. The corresponding holonomic constraint equations for these spinal regions (***φ****_Cervical_,* ***φ****_Thoracic_, and* ***φ****_Lumbar_*) can be formulated as follows:

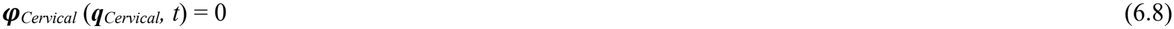

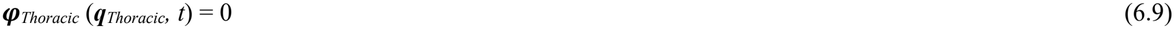

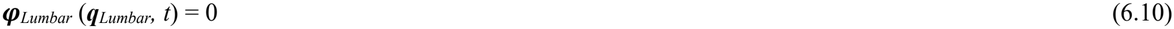

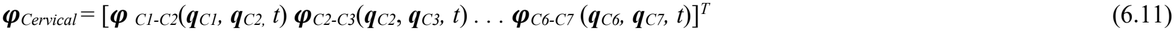

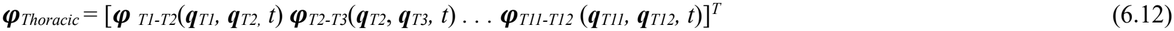

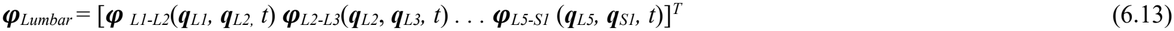

## 7 Mathematical Framework

Mathematically, when the angular change of the dominant segment reaches its maximum at a specific time point, the angular changes of the stabilizing segments should approach zero at the peak time of the dominant segment. Conversely, if the angular changes of the stabilizing segments approach their peak values at the same time point, a buckling condition is expected. Under this condition, the COM velocity would increase relative to the sequential (top-down) movement pattern, with the magnitude proportional to the first derivative of the segmental angular motion. Accordingly, the proposed stability index is defined as the ratio between the maximum first derivative of the dominant movement segment and the sum of the first derivatives of all involved segments (including the dominant segment) at the peak time of the dominant segment:

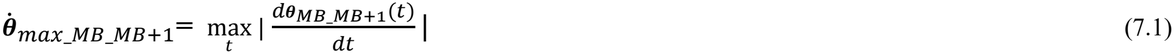

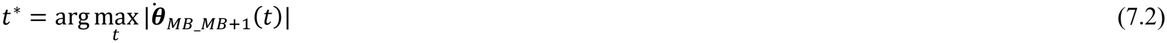

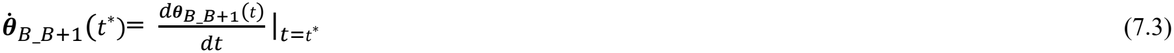

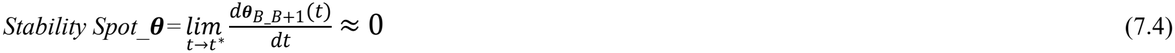

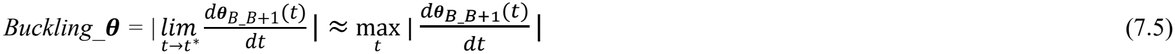

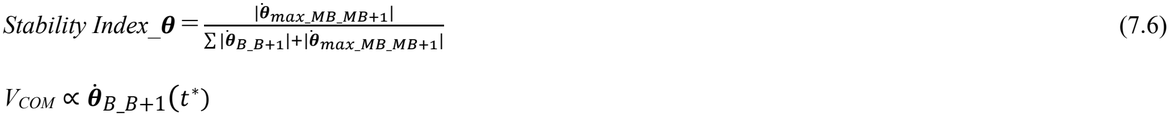

Where *θ̇* denotes the first derivative of the planar angular motion; *θ* denotes the planar angular motion; *max* denotes the maximum value; *t* represents time; *t\** is defined as the time at which the dominant segment (MB) reaches its local maximum angular velocity; *arg* denotes the argument; *MB* is the abbreviation for the dominant movement body; *B* is the abbreviation for the stabilizing body; *Stability Spot_θ* represents the stability spot (specific time points) [57] in a motion plane (i.e., sagittal, frontal, horizontal)*; Buckling_θ* represents the buckling condition in a motion plane; *Stability Index_θ* denotes the stability index in a motion plane; *V* represents linear velocity; *COM* is the abbreviation for the center of mass; |_*t*=*t*∗_ is an evaluation bar.

Again, it is important to emphasize that this mechanism is applicable only when the intervertebral angles change according to a sequential movement pattern, such as the top-down or bottom-up patterns described in Eq. (3.3).

## 8 Bodies Integration Mechanism

During either top-down or bottom-up sequential movement patterns, one segment assumes a dominant role, while other vertebral bodies may rotate in the same direction with smaller angular changes. For example, two (e.g., *α̇_L1_ > α̇_L2_ > α̇_L3_*) or three bodies (e.g., *α̇_L1_ > α̇_L2_ > α̇_L3_ > α̇_L4_*) may contribute to the same movement sequence and should therefore be considered as a single functional segment relative to the adjacent body. This apparent inconsistency reflects the possibility of a more complex movement pattern in which multiple bodies move simultaneously, rather than following strict alternation. Simultaneous segmental motion has been observed in experimental studies of asymptomatic individuals and may reflect variations in motor control strategies [46]. Similar patterns may also be hypothesised under certain clinical conditions, such as increased laxity in certain spinal segments [47], although these possibilities require further investigation. Therefore, the sign convention used in the present framework should be regarded as a simplified representation rather than a universal rule governing segmental motion.

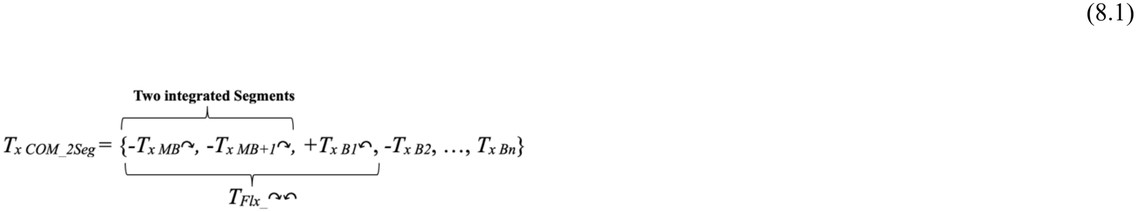

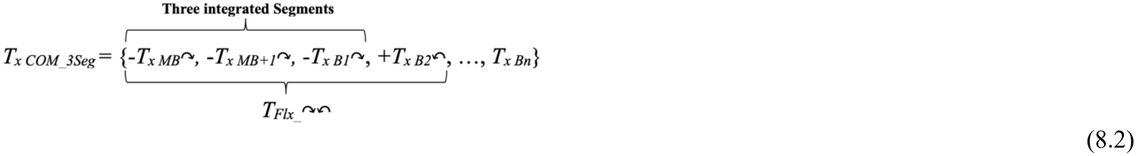

### 8.1 Two-Body Integrations

The two-body integrated condition was simulated (Fig. 8) using the following variables and formulations:

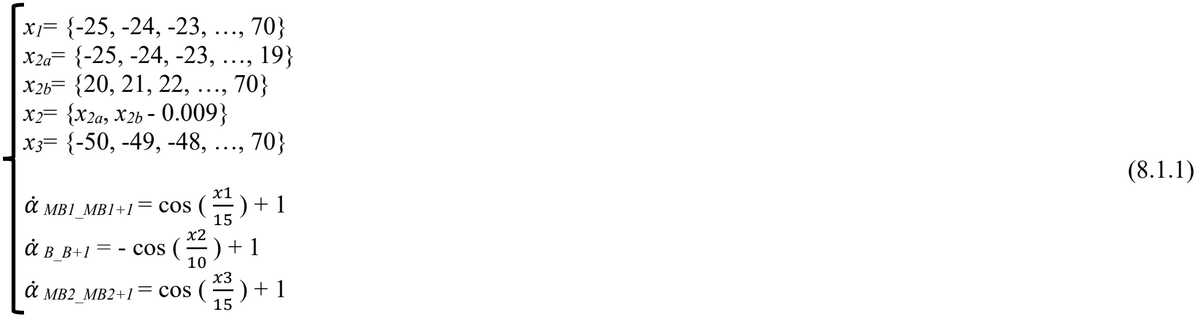

**Fig. 8.**
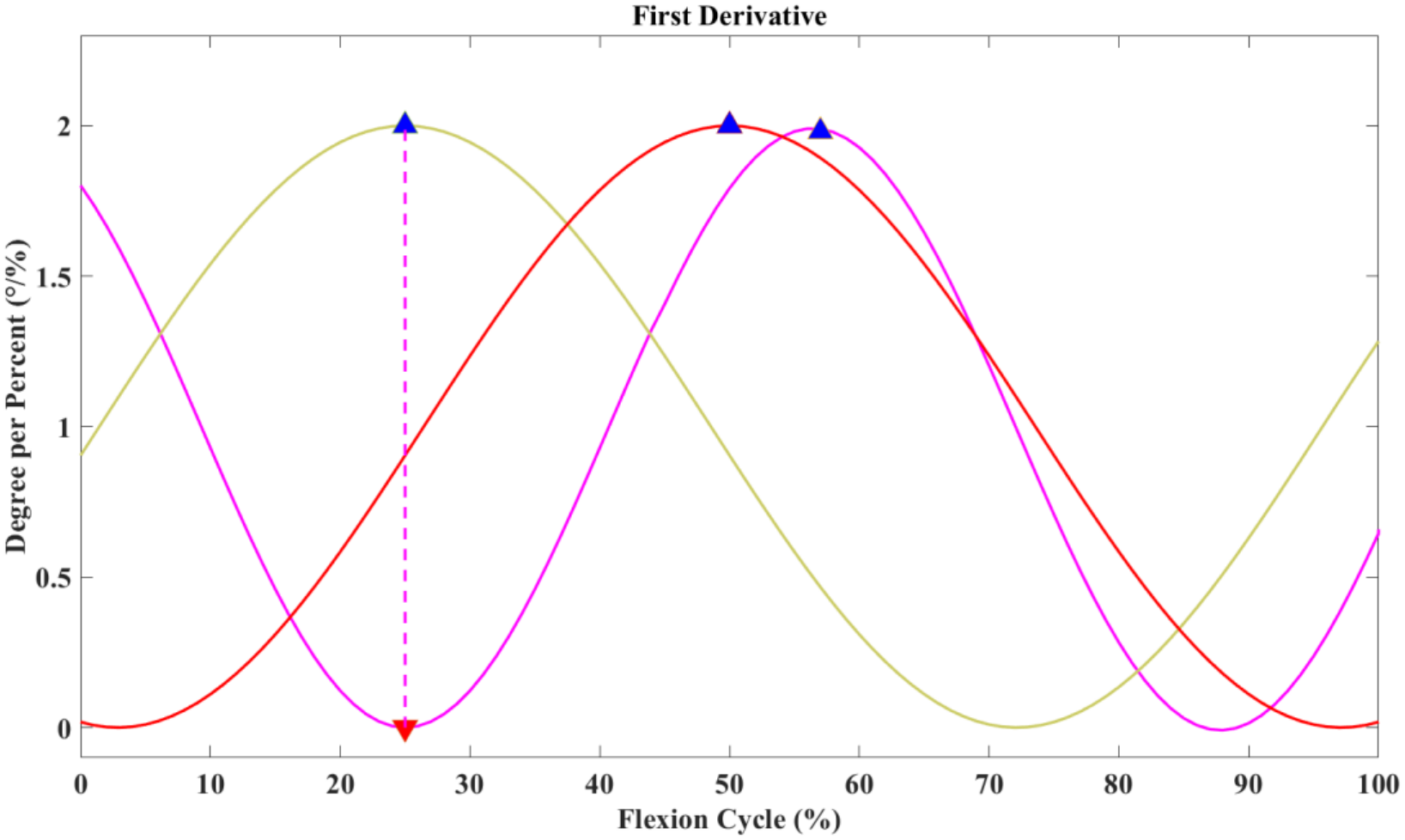
Illustration of the integrated two-body condition. The dominant movement body (mustard) leads the sequential motion, while the adjacent vertebral body (red) rotates in the same direction with a smaller angular change, together functioning as a single movement segment relative to the adjacent vertebral body. In this situation, the vertebral bodies may move more synchronously but at different angular velocities (Fig. 8 vs. Fig. 4).

Where *x1* represents the input to the formulation for the dominant movement body (mustard); *x2a* represents the first half of the data points for the stabilizing body; *x2b* represents the second half of the data points for the stabilizing body; *x2* represents the complete input for the stabilizing body (magenta); *x3* represents the input to the formulation for the non-dominant movement body (red); *α̇* represents the simulated first derivative of angular motion; *MB1 and MB2* denote the movement bodies; *B* denotes the stabilizing body.

For example, under the two-body integration condition involving L1 and L2, the L1–L2 functional segment acts as the dominant movement segment because it exhibits the greatest angular change, as indicated by the first derivative (*α̇_L1_ > α̇_L2_ > α̇_L3_*) at a specific time point. Consequently, the L3–L4 and L5–S1 segments function as stabilizing segments. (Fig. 9).

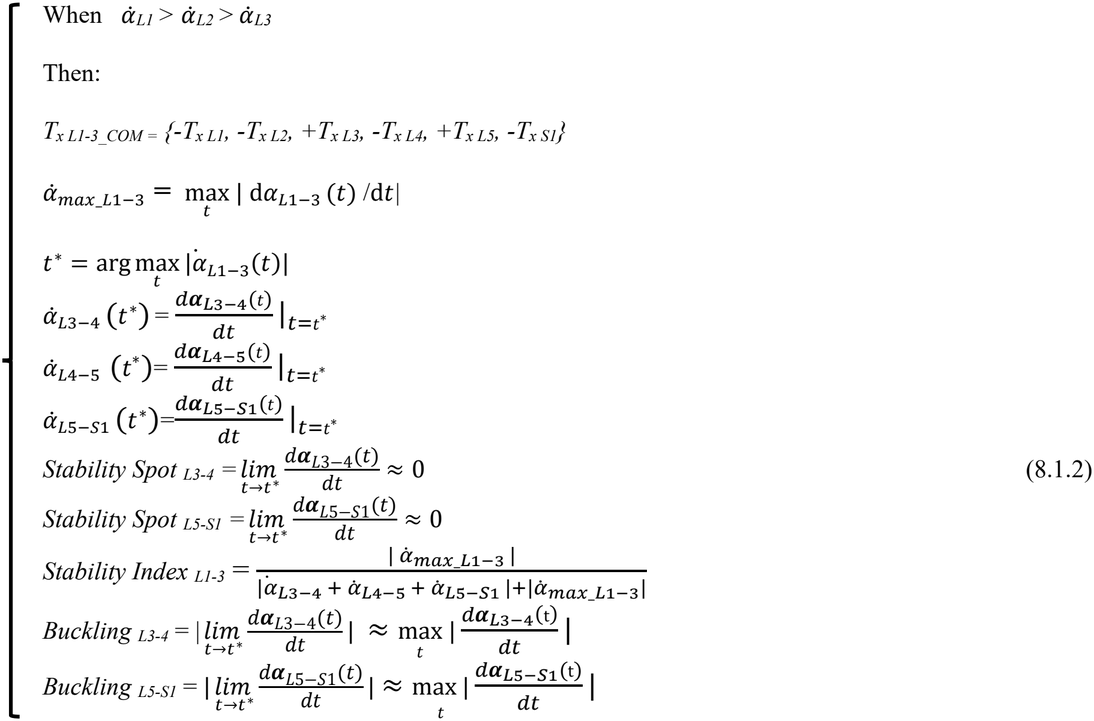

**Fig. 9.**
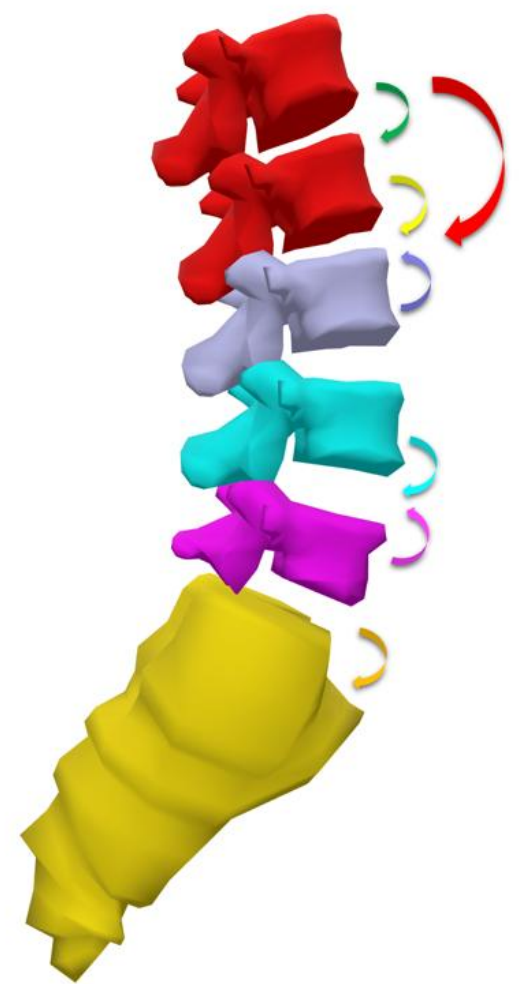
Illustration of the two-body integration condition involving L1 and L2. The integrated L1–L2 functional segment acts as the dominant movement segment because it exhibits the greatest angular change, as indicated by the first derivative (*α̇_L1_ > α̇_L2_ > α̇_L3_*) at the specified time point.

In the formulation presented in Eq. (8.1.2), the L1–L3 functional segments are considered the dominant movement segments within the two-body integration framework, based on their angular motion. Accordingly, the summation in the Stability Index includes the relevant non-dominant moving segments in addition to the dominant L1–L3 segments.

This distinction reflects the specific segment classification adopted in this formulation and clarifies the selection of segments included in the summation. The proposed interpretation of this pattern as integration requires further experimental investigation.

### 8.2 Three-Body Integrations

The three-body integrated condition was simulated (Fig. 10) using the following variables and formulations:

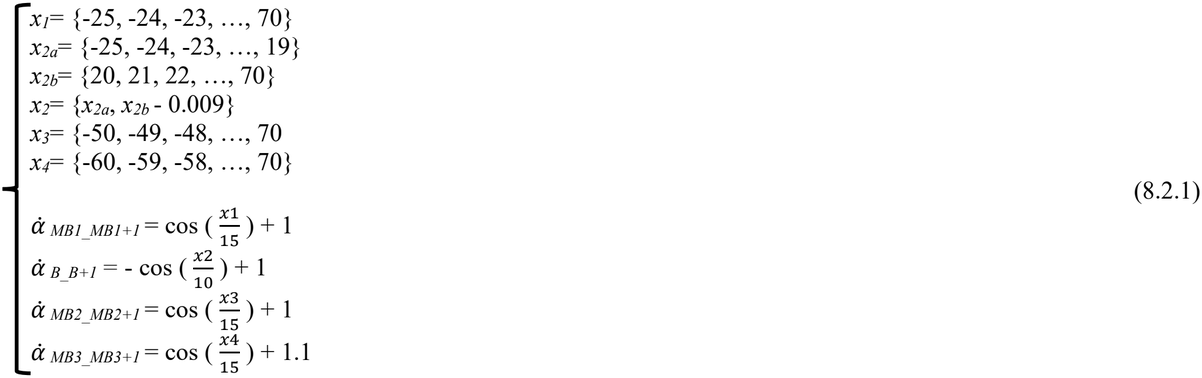

**Fig. 10.**
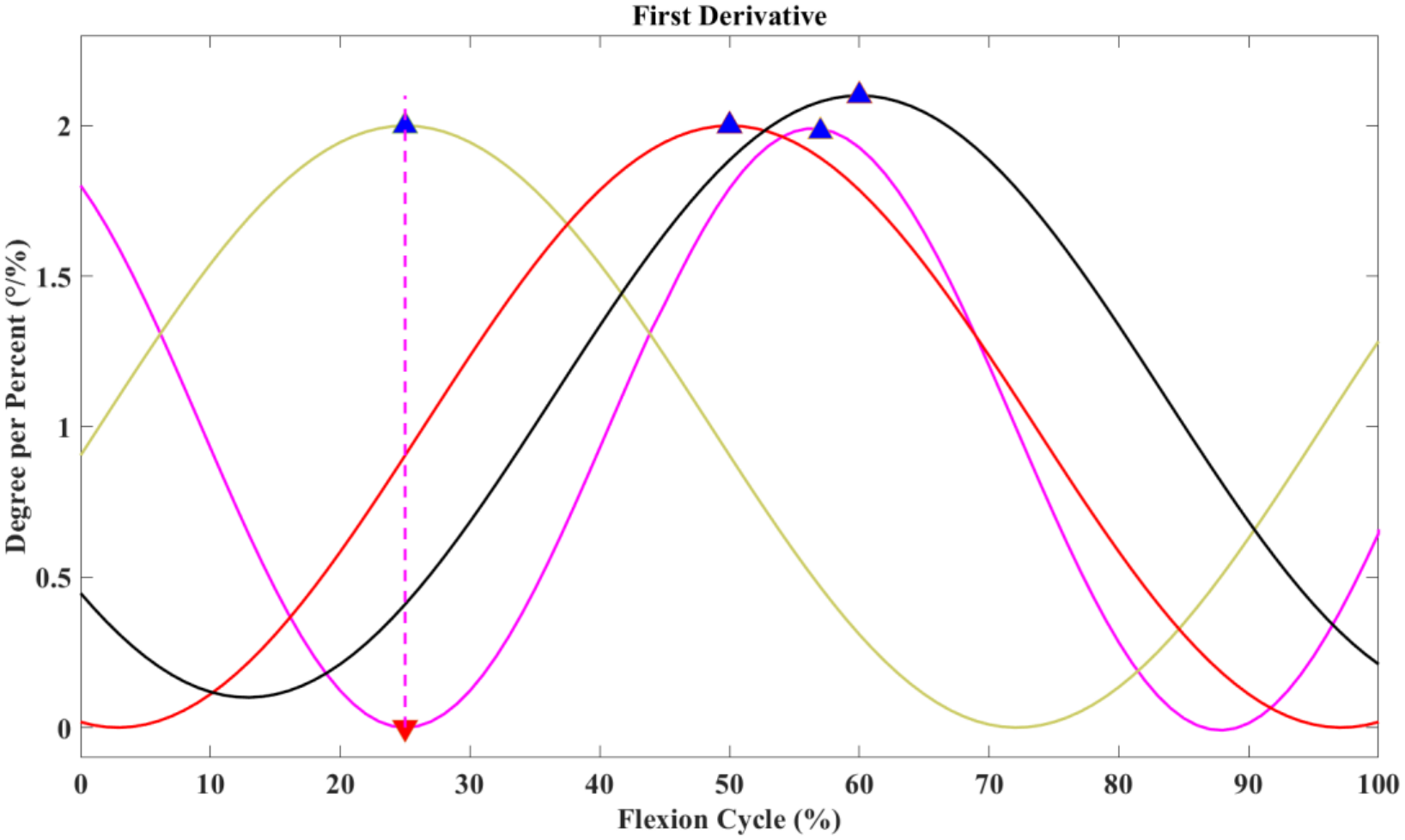
Illustration of the three-body integration condition. The dominant movement body (mustard) leads the sequential motion, while two adjacent vertebral bodies (red and black) rotate in the same direction with progressively smaller angular changes, together functioning as a single movement segment relative to the adjacent vertebral body.

Where *x1* represents the input to the formulation for the dominant movement body (mustard); *x2a* represents the first half of the data points for the stabilizing body; *x2b* represents the second half of the data points for the stabilizing body; *x2* represents the complete input for the stabilizing body (magenta); *x3* and *x4* represent the inputs to the formulation for the non-dominant movement bodies (red and black, respectively); *α̇* represents the simulated first derivative of angular motion; *MB1, MB2, and MB3* denote the movement bodies; and *B* denotes the stabilizing body.

The variables (x_3_) and (x_4_) are defined with different starting values to introduce phase shifts and illustrate non-simultaneous peaks across the three simulated movement profiles. These shifts are intended to demonstrate differences in peak timing within the proposed kinematic hypothesis, rather than abrupt changes in movement. The simulations are illustrative and do not independently demonstrate a mechanical interaction between segments or establish mechanical stability.

Under the three-body integration condition, for example involving L1–L3, the integrated L1–L4 functional segment acts as the dominant movement segment because it exhibits the greatest angular change, as indicated by the first derivative (*α̇_L1_ > α̇_L2_ > α̇_L3_ > α̇_L4_*) at a specific time point. Consequently, the L4–L5 segment functions as the stabilizing segment, whereas the L5–S1 segment acts as the non-dominant movement segment (Fig. 11). In the proposed integration model, when L4 is included in the analysis, the configuration is denoted as [L1–L3]–L4, where the integrated L1–L3 unit is treated as a single body and L4 as the adjacent body. Accordingly, the term “L1–L3 integrated unit” refers to the integrated bodies, whereas “L1–L4” refers to the segment used in the Stability Index (Eq. 8.2.2).

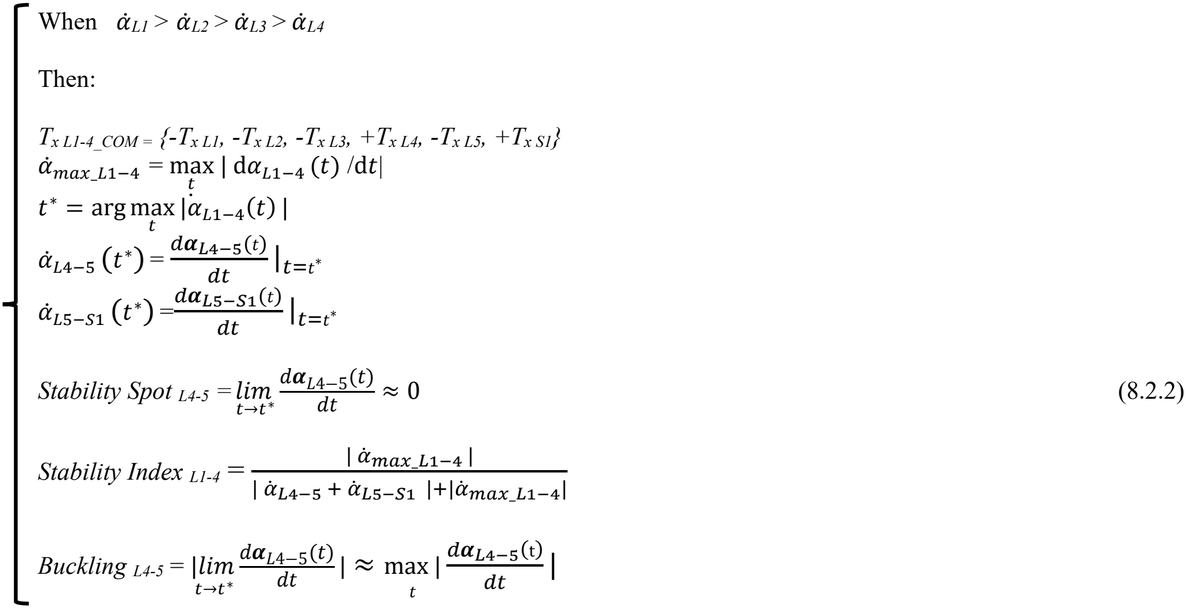

**Fig. 11.**
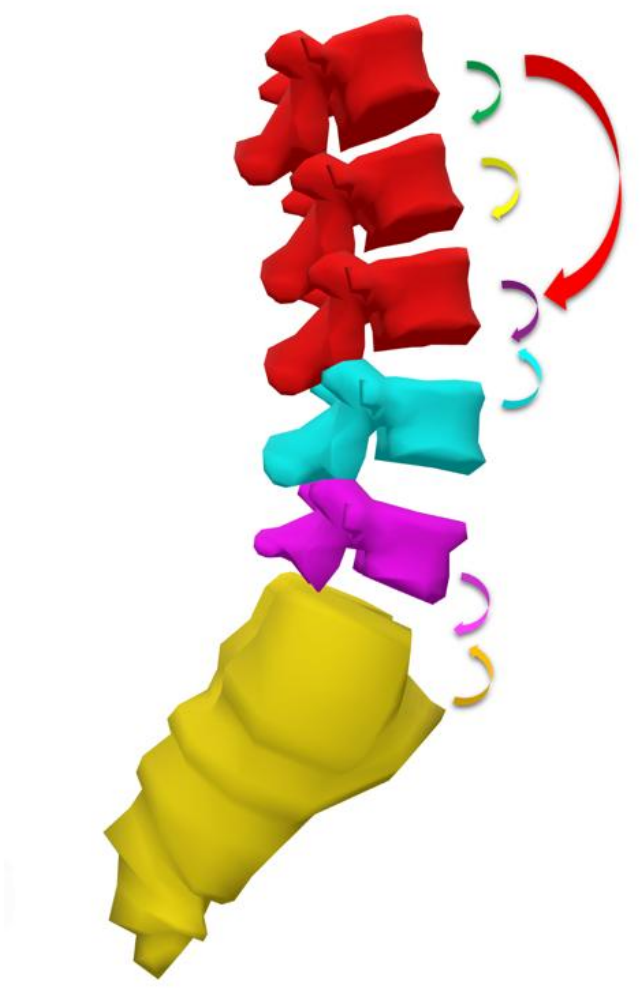
Illustration of the three-body integration condition involving L1–L3. The integrated L1–L3 functional segment acts as the dominant movement segment because it exhibits the greatest angular change, as indicated by the first derivative (*α̇_L1_ > α̇_L2_ > α̇_L3_ > α̇_L4_*) at the specified time point.

### 8.3 In vivo quantitative fluoroscopy

#### 8.3.1 Definition, objectives, and hypotheses

Sequential movement patterns (e.g., top-down) would be expected from any kinematic interactions visible in continuous data, justifying how levels move, speed up, and slow down in interactions with the rotational velocity peak time. These peaks are not limited to the global (overall peak; thus, local peaks (determined by an algorithm) could provide further information. For the analysis, velocity peaks were classified as either augmenting (AP) or opposing peaks (OP). An augmenting peak was defined as a peak occurring in the direction of movement (i.e., descending during flexion and ascending during return), indicating an increase in velocity over a given time period; these peaks were identified as either local or global peaks. In contrast, an opposing peak was defined as a peak occurring opposing to the direction of movement (i.e., ascending during flexion and descending during return), reflecting a decrease in velocity over time; these peaks were identified as local peaks only. Interactions between the AP of one spinal segment (e.g., L2–L3) and the OPs of other segments (e.g., L3–L4, L4–L5, and L5–S1) were assessed by identifying the OP(s) temporally closest to each AP. These interactions were subsequently classified as advanced, contemporaneous, or delayed. Accordingly, the purpose of this part was to identify temporal interactions by determining the closest specific OP(s) to each AP, with the constraint that each OP could interact with only one AP. It was hypothesized that at least one OP would be associated with each AP.

Sequential movement patterns (e.g., top-down) can be identified from kinematic interactions in continuous data, providing insight into how individual spinal segments move, accelerate, and decelerate in relation to the time of peak rotational velocity. These peaks are not necessarily limited to the global peak (i.e., the overall maximum); local peaks, identified using an algorithm, may provide additional information about intersegmental interactions.

For the analysis, velocity peaks were classified as either augmenting peaks (APs) or opposing peaks (OPs). An AP was defined as a peak occurring in the direction of movement (i.e., descending during flexion and ascending during return), representing an increase in velocity over a given time interval. APs were identified as either local or global peaks. In contrast, an OP was defined as a peak occurring opposite to the direction of movement (i.e., ascending during flexion and descending during return), representing a decrease in velocity over time. OPs were identified as local peaks only.

Interactions between an AP of one spinal segment (e.g., L2–L3) and the OPs of other segments (e.g., L3–L4, L4–L5, and L5–S1) were assessed by identifying the temporally closest OP(s) to each AP. These interactions were subsequently classified as advanced, contemporaneous, or delayed, according to the temporal relationship between the peaks. Thus, the purpose of this analysis was to characterize temporal interactions by identifying the closest specific OP(s) associated with each AP, subject to the constraint that each OP could be assigned to only one AP. It was hypothesized that at least one OP would be associated with each AP.

#### 8.3.2 Dataset

The dataset comprised L2–S1 rotational angles from 127 asymptomatic participants (AC. Breen & Breen, 2022) who performed flexion and return movements with restricted pelvic motion while dynamic fluoroscopic images were acquired (Table 1).

**Table 1.** Demographic information of the subjects with and without considering gender.

| **Gender** | **Number** | ***Age (year)*** |  |  | ***Height (m)*** |  |  | ***Weight (kg)*** |  |  | ***BMI (kg/m<sup>2</sup>)*** |  |  |
|  |  | ***Mean*** | ***SD*** | ***Range*** | **Mean** | **SD** | **Range** | ***Mean*** | ***SD*** | ***Range*** | **Mean** | **SD** | **Range** |
|---|---|---|---|---|---|---|---|---|---|---|---|---|---|
| **Male** | *68* | *34.34* | *13.09* | *22.00–70.00* | 1.79 | 0.06 | 1.65–1.94 | *80.69* | *9.38* | *63.00–112.40* | 24.91 | 2.35 | 18.99–31.80 |
| **Female** | *59* | *43.27* | *12.89* | *21.00–69.00* | 1.66 | 0.06 | 1.53–1.78 | *62.91* | *7.96* | *47.60–79.00* | 22.74 | 2.90 | 16.03–29.01 |
| **All** | *127* | *38.56* | *13.70* | *21.00–70.00* | 1.73 | 0.09 | 1.53–1.94 | *72.30* | *12.45* | *47.60–112.40* | 23.89 | 2.83 | 16.03–31.80 |

#### 8.3.3 Local peak analysis

The peaks of the rotational velocity curves for the four motion segments (i.e., L2–L3, L3–L4, L4–L5, and L5–S1) were extracted using MATLAB functions (Figure 12). Peaks were classified as augmenting peaks (APs) or opposing peaks (OPs), depending on whether they occurred in or opposite to the direction of movement, respectively. APs were further classified as global or local peaks. A global peak was defined as the peak with the highest absolute value across the entire movement phase (i.e., flexion or return), whereas local peaks were defined as other local extrema within that phase. All OPs were considered local peaks only (Figure 12). During flexion, local minima and maxima represented APs (global and local) and OPs, respectively; these assignments were reversed during the return phase. A motion segment exhibiting no local peaks, with only a global AP, was classified as mono.

**Fig 12.**
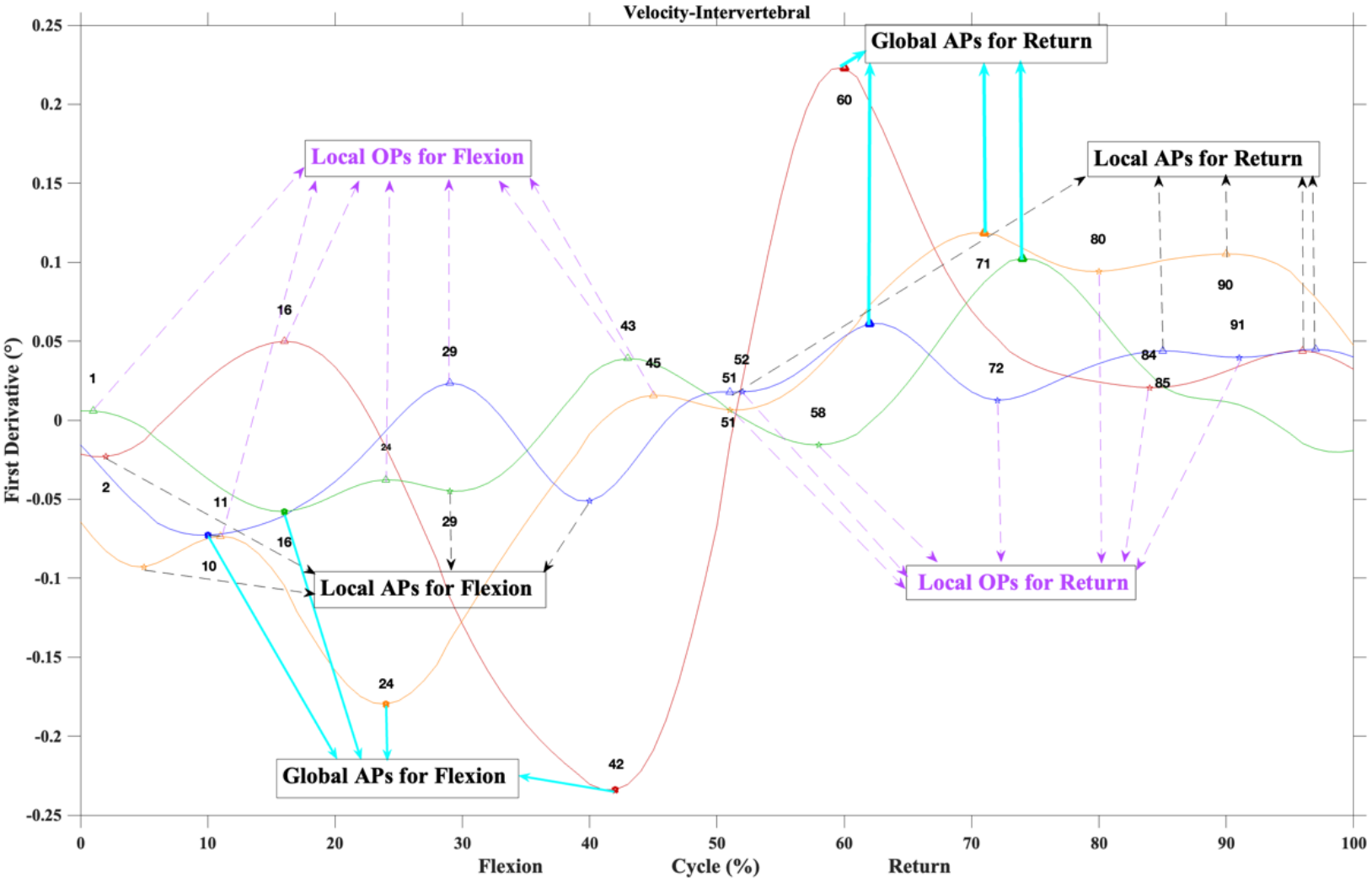
Extraction of peaks from the rotational velocity curves of the four lumbar motion segments (L2–L3, L3–L4, L4–L5, and L5–S1) using MATLAB functions. Peaks were classified as augmenting peaks (APs) or opposing peaks (OPs). APs were further classified as global peaks (overall maxima or minima across the entire movement phase; cyan arrows) or local peaks (all other APs; black arrows), whereas all OPs were considered local peaks only (magenta arrows). During flexion, local minima and maxima represented APs and OPs, respectively; these assignments were reversed during the return phase.

In the next step, an algorithm matched each OP of a given segment to the temporally nearest AP among the other segments by calculating the minimum temporal difference (TD) (Equation 5)(Figure 13). For example, each OP from L2–L3 was matched to the temporally nearest AP from L3–L4, L4–L5, or L5–S1. Each OP could be assigned to only one AP; however, an AP could be associated with multiple OPs if they had identical minimum TDs (Figure 14 and 15).

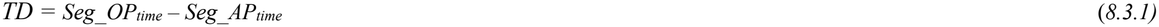

**Fig 13.**
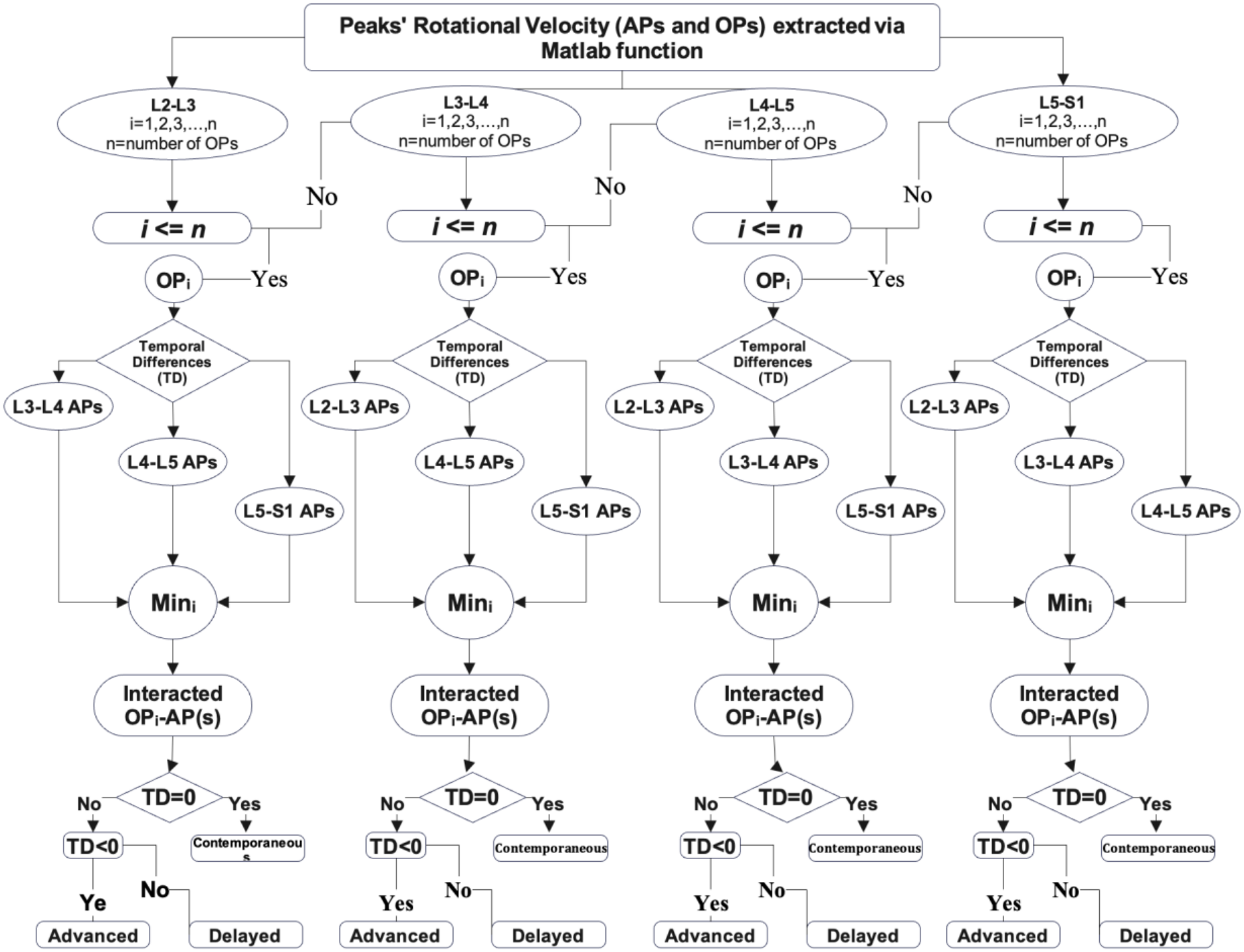
Algorithm for matching each opposing peak (OP) of a given segment with the temporally nearest augmenting peak (AP) of the other segments for each participant. OP: opposing peak; AP: augmenting peak; TD: temporal difference; Min: minimum. i denotes the index for numbering OPs; n is the total number of OPs.

**Fig 14.**
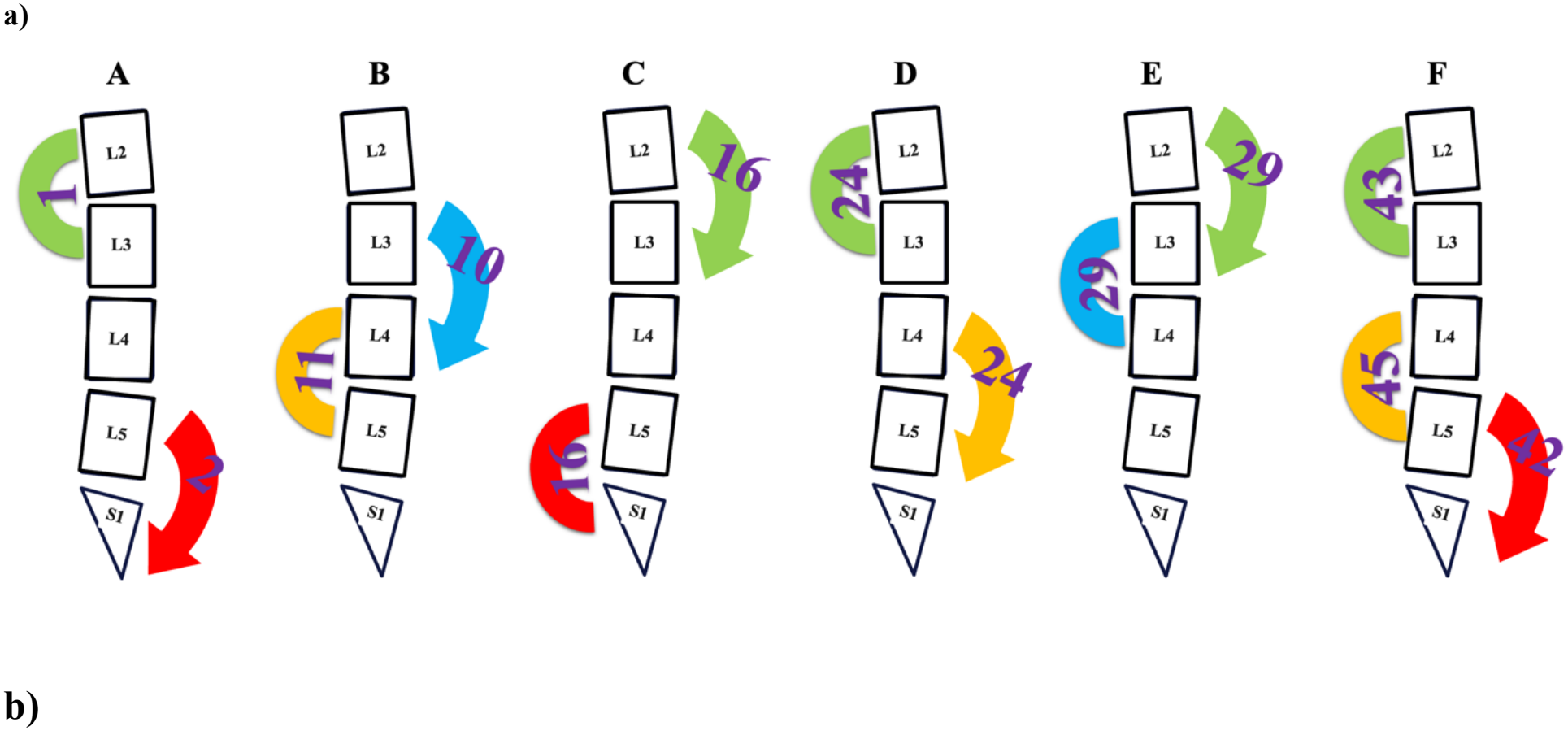
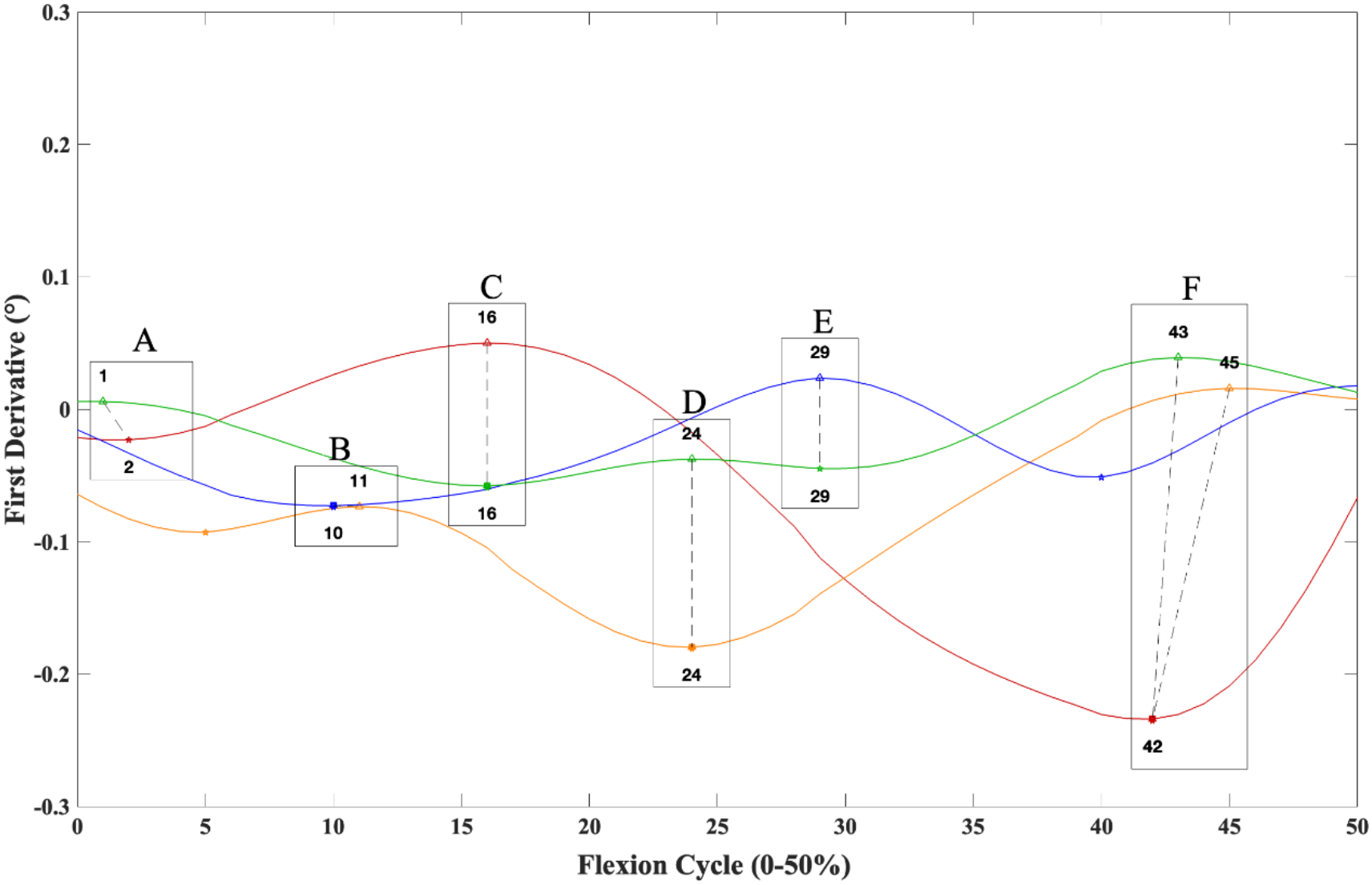
Interactions between lumbar motion segments during the flexion phase for a participant. (a) Schematic representation of segmental interactions, with APs indicated by curved arrows and OPs by curved lines. The percentages of the flexion cycle at which interactions A–F occur are indicated. (b) Rotational velocity curves illustrating the peak interactions. Numbers indicate the percentage of the flexion cycle at which the temporal interactions occur. In panel F, two OPs are associated with a single AP, consistent with the matching algorithm, which identifies the temporally nearest AP for each OP.

**Fig 15.**
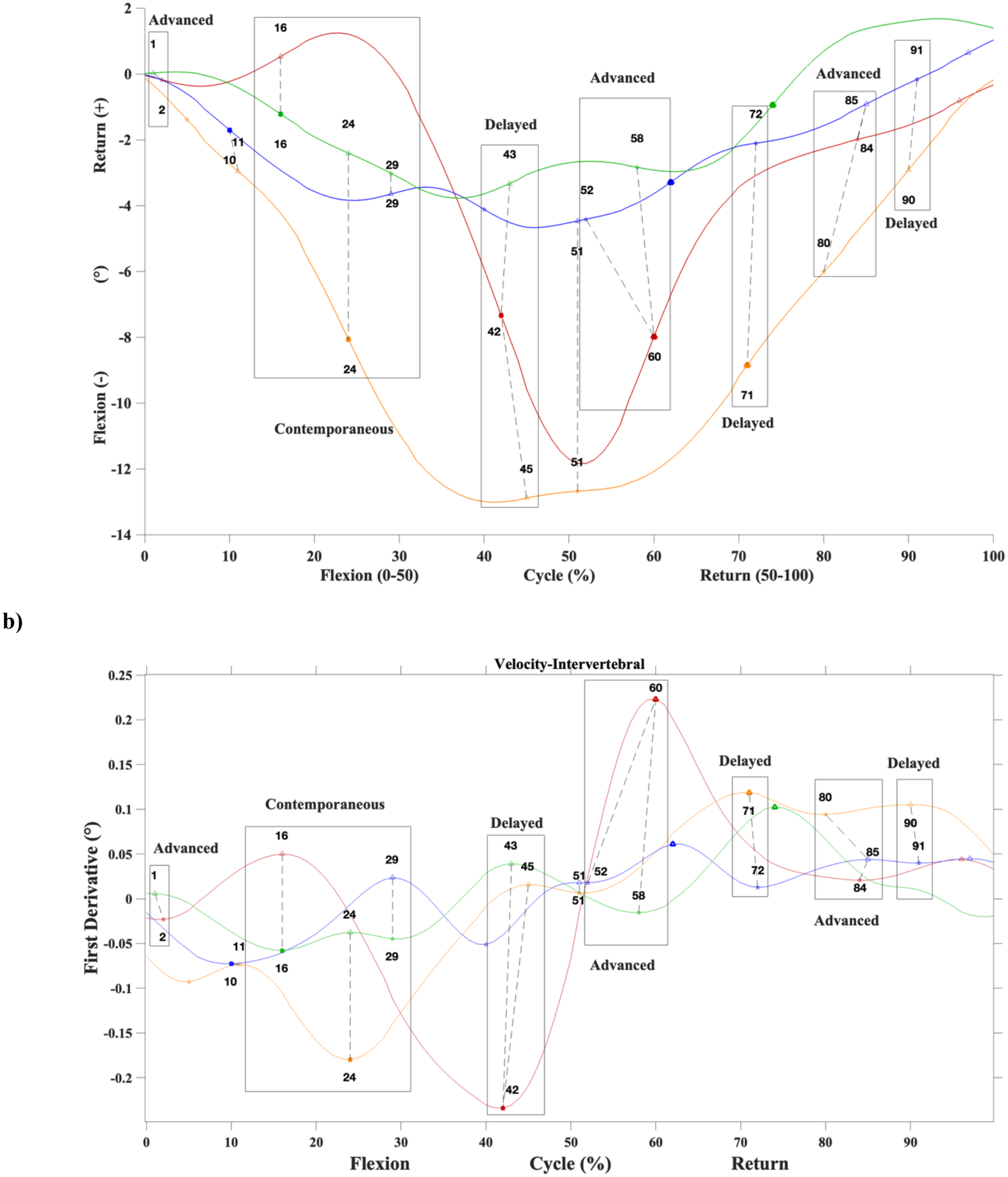
(a) Segmental angles with marked augmenting and opposing inflection points for an asymptomatic participant during the two movement phases: flexion (0–50%; −) and return (50–100%; +). (b) First derivatives of the segmental angles, showing augmenting and opposing peaks during the corresponding phases. Segment colours: L5–S1, red; L4–L5, orange; L3–L4, blue; and L2–L3, green. Bold markers indicate global augmenting peaks (the main minimum during flexion and the main maximum during return), whereas smaller markers indicate local augmenting and opposing peaks. Temporal interactions are classified as advanced (OP < AP), contemporaneous (OP = AP), or delayed (OP > AP). Not all peaks have corresponding interactions; examples include the blue star at 40% of flexion and the global peaks of L2–L3 and L3–L4 (green and blue triangles, respectively) during the return phase.

where ***TD*** is the temporal difference; ***Seg*** denotes the segment abbreviation (i.e., L2-L3, L3-L4, L4-L5, and L5-S1); ***OP_time_*** is the opposing peak timing (expressed as a percentage of the movement cycle); and ***AP_time_*** is the augmenting peak timing (expressed as a percentage of the movement cycle).

#### 8.3.4 Temporal interactions between APs and OPs

Temporal interactions between APs and OPs were classified as advanced, contemporaneous, or delayed, depending on the relative timing of the peaks. An interaction was classified as advanced when *Seg_OP_time_* preceded *Seg_AP_time_*, contemporaneous when *Seg_OP_time_* equalled *Seg_AP_time_*, and delayed when *Seg_OP_time_* followed *Seg_AP_time_* (Figure 15 and 16).

**Fig 16.**
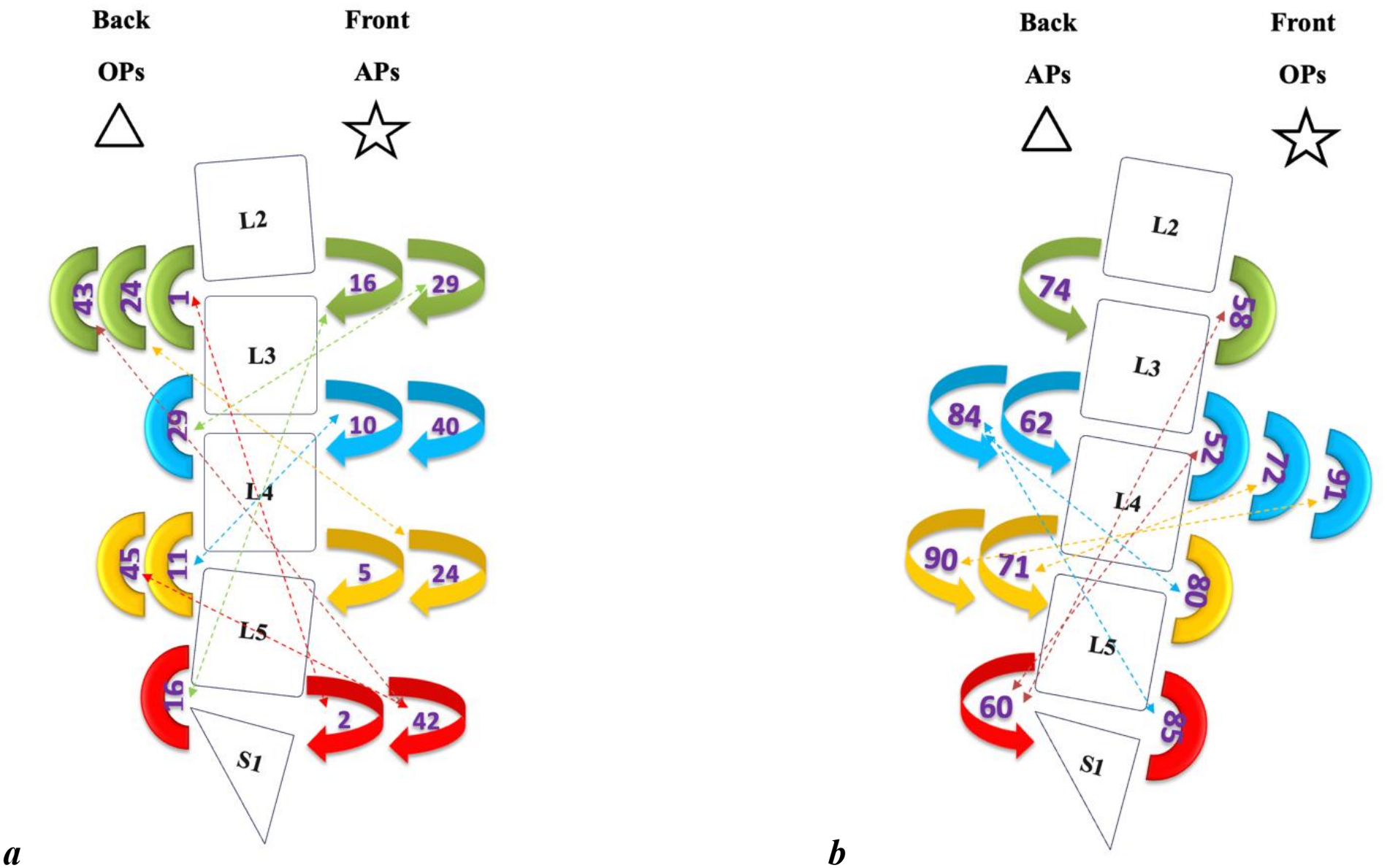
Peak interactions in rotational velocity corresponding to Figure 15. Curved arrows and lines represent augmenting peaks (APs) and opposing peaks (OPs), respectively. Double-headed dashed arrows and associated numbers (%) indicate the matched peaks and their temporal interactions, expressed as percentages of the movement cycle. For each lumbar segment, the front and back numbers (%) correspond to the star and triangle markers, respectively. (a) Flexion: the front values represent APs (star markers in Figure 15), whereas the back values represent OPs (triangle markers in Figure 15). (b) Return: the front values represent OPs (star markers), whereas the back values represent APs (triangle markers).

A countermovement interaction was defined as an OP occurring in the direction opposite to the ongoing movement phase, namely, a return movement during flexion (velocity > 0; Figure 14bA, 14bC, and 14bE) or a flexion movement during the return phase (velocity < 0).

#### 8.3.5 Statistical analysis

Descriptive statistics were used to quantify the number and ranges of APs and OPs, as well as their temporal interactions, classified according to global and local peaks during the flexion and return phases. All statistical analyses were performed using SPSS software (version 27; IBM Corp., Chicago, IL, USA).

#### 8.3.6 Peak classification analysis

Table 2 presents the descriptive statistics for peak classification. The total number of APs exceeded that of OPs during both flexion (948 vs. 560) and return (939 vs. 541). The ranges of the number of APs and OPs per participant were 5– 11 and 1–8, respectively. However, some participants exhibited at least one motion segment without any local peaks, classified as a mono-peak pattern in Table 2 (flexion: 59; return: 74).

**Table 2.** Descriptive statistics of augmenting and opposing peaks identified from the first derivatives of segmental angles in 127 participants during the standing flexion–return task. Results are presented for the overall lumbar spine (without segmental distinction) according to four classifications: (1) global and local peaks, (2) global peaks, (3) local peaks, and (4) mono-peak patterns. Results are also reported separately for each spinal segment (L5–S1, L4–L5, L3–L4, and L2–L3). All values represent counts of peaks or peak interactions.

| **Phase** | **Analysis condition** | ***Augmenting peak*** |  | ***Opposing peak*** |  | ***Total peak*** |  | ***Interactions*** | ***Sub*** | ***Segments*** |  |  |  |  |  |  |  |
|  |  |  |  |  |  |  |  |  |  | ***L5S1*** |  | ***L4L5*** |  | ***L3L4*** |  | ***L2L3*** |  |
|  |  | ***N*** | ***Rg*** | ***N*** | ***Rg*** | ***N*** | ***Rg*** | ***N*** | ***N*** | ***IAP*** | ***IOP*** | ***IAP*** | ***IOP*** | ***IAP*** | ***IOP*** | ***IAP*** | ***IOP*** |
|---|---|---|---|---|---|---|---|---|---|---|---|---|---|---|---|---|---|
| **Flexion** | ***Global and Local Peaks*** | *948* | *5-11* | *560* | *1-8* | *1508* | *6-19* | *615* | *127* | *142* | *194* | *138* | *149* | *135* | *116* | *150* | *156* |
|  | ***Global Peaks*** | 508 | *4* |  |  |  |  | 394 | 127 | 78 | 133 | 78 | 105 | 88 | 54 | 150 | 102 |
|  | ***Local Peaks*** | *440* | *1-7* |  |  |  |  | *221* | *90* | *64* | *61* | *60* | *44* | *47* | *62* | *50* | *54* |
|  | ***Mono Peak*** | *59* | *1* | *0* | *0* | *59* | *1* | *0* | *59* | *6* | *0* | *16* | *0* | *25* | *0* | *12* | *0* |
|  | ***L5-S1*** | *260* | *1-3* | *176* | *0-3* | *436* | *1-6* | 133 G, 61 L | 121 |  | ***194*** | *43* |  | *74* |  | *77* |  |
|  | ***L4-L5*** | *240* | *1-3* | *140* | *0-3* | *380* | *1-6* | 105 G, 44 L | 106 | *41* |  |  | ***149*** | *26* |  | *82* |  |
|  | ***L3-L4*** | *217* | *1-3* | *105* | *0-2* | *322* | *1-5* | 54 G, 62 L | 92 | *36* |  | *39* |  |  | ***116*** | *41* |  |
|  | ***L2-L3*** | *231* | *1-3* | *139* | *0-3* | *370* | *1-7* | 102 G, 54 L | 107 | *65* |  | *56* |  | *35* |  |  | ***156*** |
| **Return** | ***Global and Local Peaks*** | 939 | *5-11* | *541* | *1-8* | *1480* | *6-18* | 584 | 127 | 132 | 190 | 138 | 130 | 148 | 114 | 166 | 150 |
|  | ***Global Peaks*** | *508* | *4* |  |  |  |  | *333* | *124* | *64* | *117* | *64* | *75* | *92* | *52* | *113* | *89* |
|  | ***Local Peaks*** | 431 | *1-7* |  |  |  |  | 251 | 103 | 68 | 73 | 74 | 55 | 56 | 62 | 53 | 61 |
|  | ***Mono Peak*** | 74 | *1* | *0* | *0* | *74* | *1* | 0 | 74 | 5 | 0 | 23 | 0 | 32 | 0 | 14 | 0 |
|  | ***L5-S1*** | 281 | *1-3* | *181* | *0-3* | *462* | *1-6* | 117 G, 73 L | 122 |  | **190** | 53 |  | 69 |  | 68 |  |
|  | ***L4-L5*** | 225 | *1-3* | *120* | *0-3* | *345* | *1-6* | 75 G, 55 L | 101 | 46 |  |  | **130** | 30 |  | 54 |  |
|  | ***L3-L4*** | 209 | *1-4* | *101* | *0-3* | *310* | *1-7* | 52 G, 62 L | 83 | 29 |  | 41 |  |  | **114** | 44 |  |
|  | ***L2-L3*** | 224 | *1-4* | *139* | *0-3* | *363* | *1-7* | 89 G, 61 L | 99 | 57 |  | 44 |  | 49 |  |  | **150** |

**Abbreviations: N,** number of peaks or interactions**; Rg**, range (minimum–maximum) of peak counts**; Sub,** subject**; IAP,** interacting augmenting peak**; IOP,** interacting opposing peak**; G,** global**; L,** local**; Mono peak,** a segmental movement without any local peak**,** according to the algorithm criteria.

Regardless of peak classification (global or local), the analysis based on OPs identified 615 and 584 temporal interactions during flexion and return, respectively. During flexion, all 127 participants exhibited at least one interaction involving the global AP; however, this was not the case for local APs (n = 90). During the return phase, interactions involving global and local APs were observed in 124 and 103 participants, respectively, rather than in all participants.

In both movement phases, global APs (IAPs) at the upper lumbar levels were more frequently involved in interactions than those at the lower levels. However, the local peak analysis revealed different patterns at the middle lumbar levels. During flexion, L3–L4 was more frequently involved as an IOP than as an IAP (62 vs. 47), whereas L4–L5 was more frequently involved as an IAP than as an IOP (60 vs. 44). During return, L4–L5 also showed a greater number of interactions as an IAP than as an IOP (74 vs. 55).

### 8.4. Finite element analysis of in vivo quantitative fluoroscopy data

This analysis aimed to investigate interactions among vertebral torques in six asymptomatic individuals (Table 3) during flexion–return movements, using kinematic data acquired through quantitative fluoroscopy (QF) (Figure 17). Further details of the measurement protocol are provided in previous studies [55].

**Fig 17.**
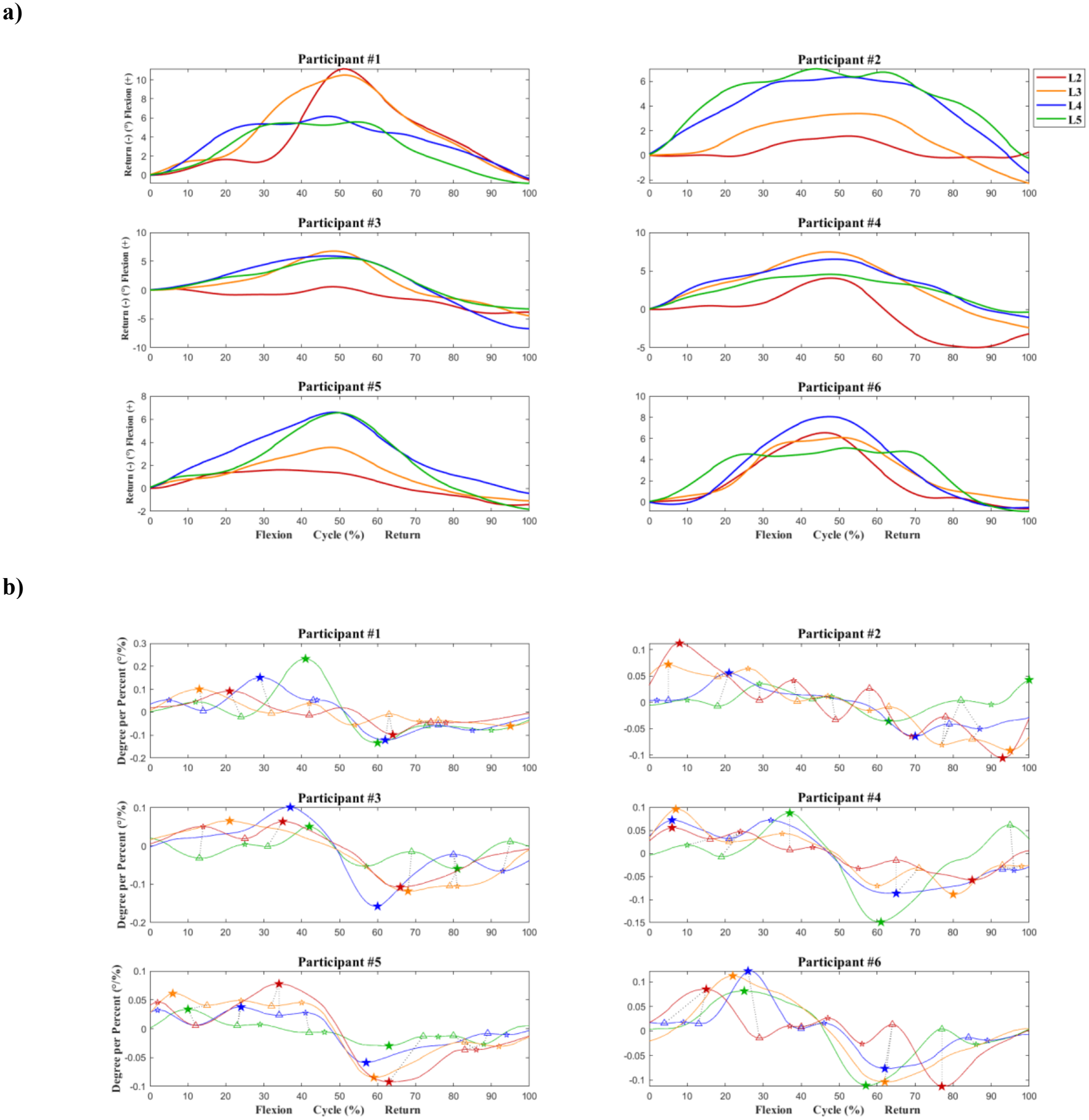
Sagittal-plane kinematics derived from quantitative fluoroscopy (QF) data of six participants: (a) angular motion; (b) angular velocity.

**Table 3.** Demographic characteristics of the six participants.

| **Participants Number** | **Age** | **Height** | **Weight** | **Sex** |
|---|---|---|---|---|
| #1 | 48 | 1.63 | 52.70 | 'F' |
| #2 | 53 | 1.62 | 62.00 | 'F' |
| #3 | 52 | 1.65 | 77.00 | 'F' |
| #4 | 40 | 1.70 | 74.00 | 'F' |
| #5 | 64 | 1.70 | 76.00 | 'M' |
| #6 | 64 | 1.83 | 88.90 | 'M' |
| **Mean** | **53.50** | **1.69** | **71.77** | **4F/2M** |
| **SD** | **8.52** | **0.07** | **11.57** | **F>M** |

To evaluate vertebral torque interactions, an L1–L5 lumbar finite element model (Figure 18) [58] was used to derive rigid vertebral kinematics from the QF data (i.e., L2-L5). Owing to the specific requirements of the finite element model, data from only six participants (n = 6) could be processed to obtain approximately complete flexion–return cycles [51]. However, the observed segmental movement patterns did not consistently follow a sequential top-down pattern during flexion, and only one participant (participant #4) exhibited a bottom-up pattern during return (Figure 17). Therefore, these simulations were intended primarily to demonstrate the potential existence of action–reaction torque interactions among vertebrae rather than to establish the passive dynamic stability mechanism. As previously described, sequential top-down or bottom-up movement patterns were considered prerequisites for the proposed passive dynamic stability mechanism.

**Fig 18.**
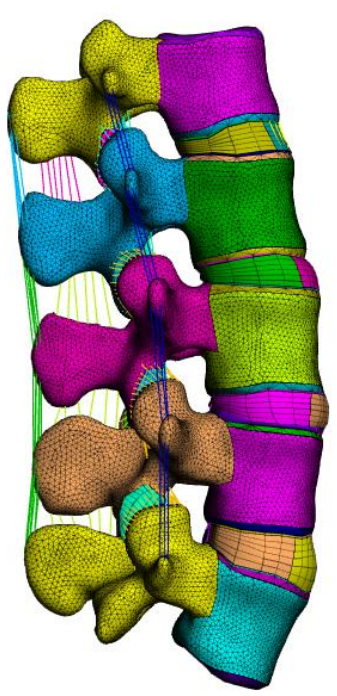
A lumbar finite element (FE) model developed in the FEBio environment, based on a 49-year-old asymptomatic female, was used to simulate intervertebral movements. The hybrid-mesh model, comprising hexahedral and linear tetrahedral elements, included the L1–L5 vertebrae (cortical and trabecular bone), intervertebral discs, vertebral endplates, cartilaginous endplates, nucleus pulposus, annulus matrix, annulus fibers, facet cartilage, and intervertebral ligaments. The material properties of these structures were adopted from Finley et al. (2018) [58]. All simulations were performed using FEBio Studio (version 2.3.0).

Figure 19b shows clear interaction peaks between L2 (red) and L3 (orange) in participants #2, #3, and #5; between L3 (orange) and L4 (blue) in participants #1, #2, #4, and #5; and between L4 (blue) and L5 (green) in participant #6, during the flexion (0–50%) and return (50–100%) phases.

**Fig 19.**
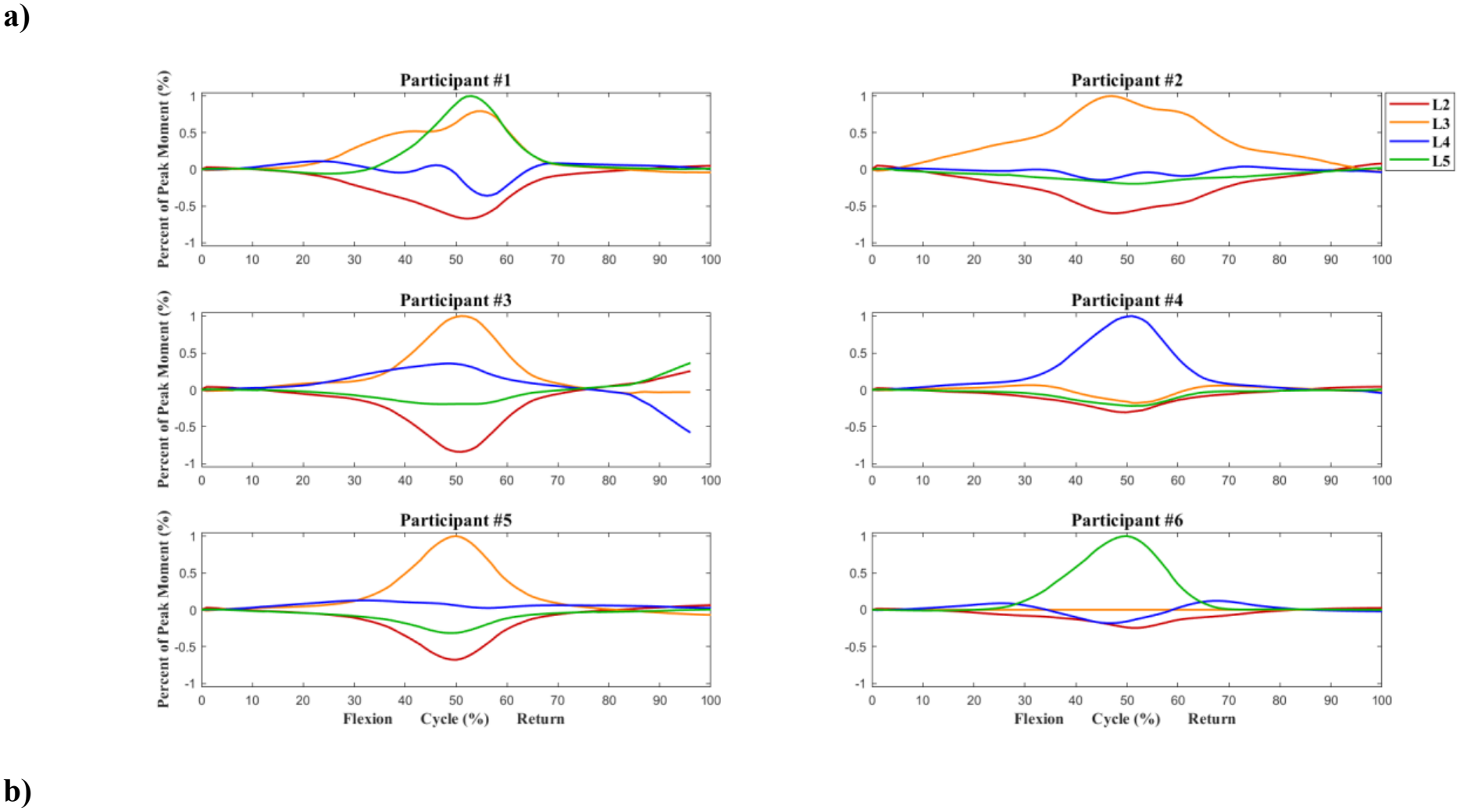
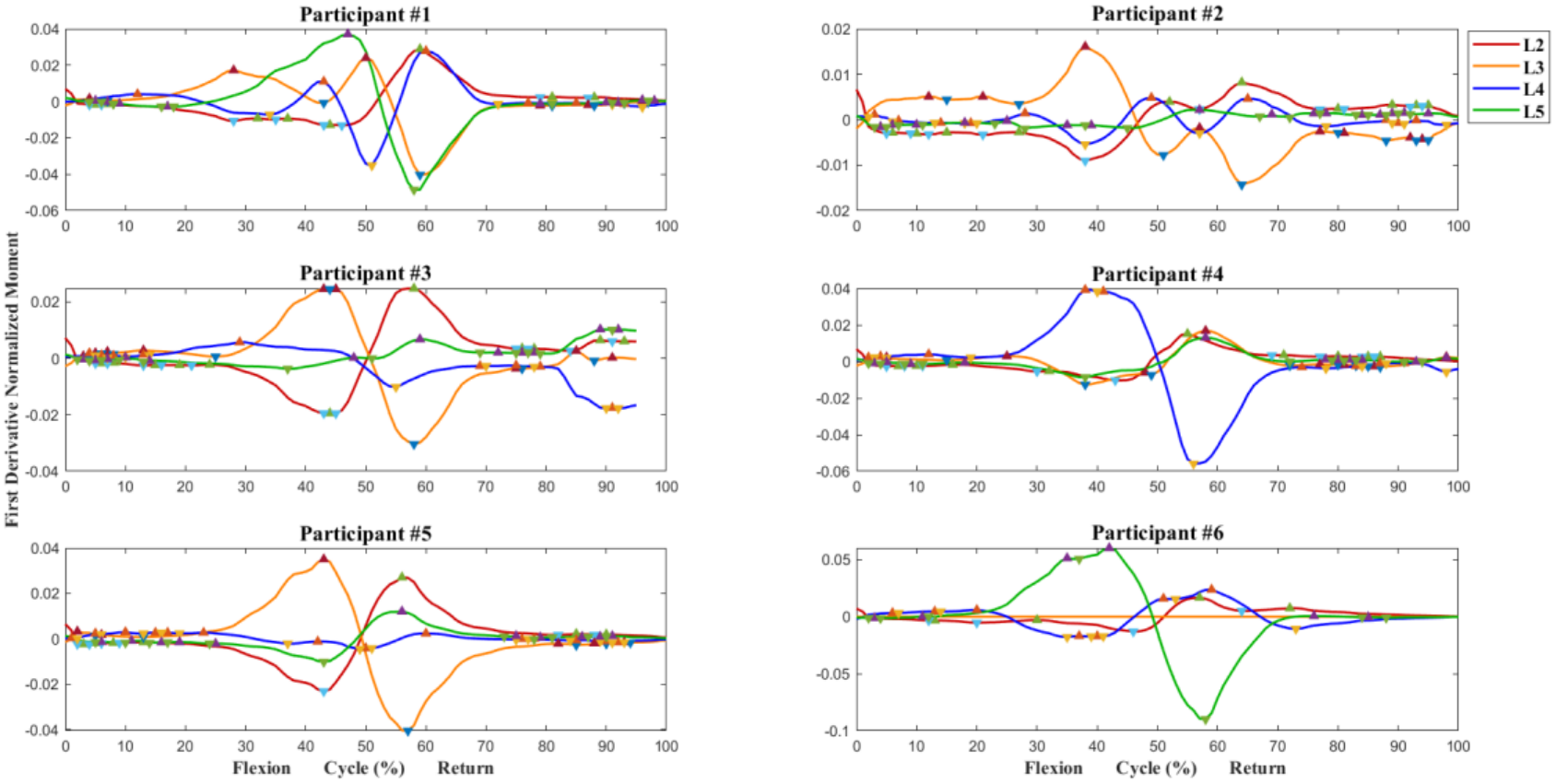
Kinetic data from finite element analyses of six participants: (a) vertebral torques normalized to the peak torque of each vertebra; (b) first derivatives of vertebral torques. The first-derivative data were smoothed using a three-point moving average as a conservative approach to reduce the number of peaks in the original data.

### 8.5 In vivo torque measurement in patients

An in vivo patient study employed a telemetered vertebral body implant to replace a fractured vertebral body (e.g., L1 or L3) and its adjacent intervertebral discs, enabling direct measurement of forces and torque components in the anterior spinal column, with a torque resolution of less than 0.01 Nm [59]. This experimental configuration is analogous to the proposed three-body integration hypothesis, as the posterior spinal column was surgically stabilized before vertebral body replacement.

The flexion–extension moment data were obtained from the OrthoLoad dataset, sampled at 100 Hz, and included Patients #1 and #4 using the following trials: Patient #1, wp1_141211_1_76.akf and wp1_141211_1_78.akf; Patient #4, wp4_071011_1_51.akf and wp4_130109_1_17.akf. The torque signals were low-pass filtered at 3 Hz, and their time derivatives were calculated using MATLAB’s diff function. As shown in Fig. 20, the first derivative of the measured torque, representing the rate of change of torque, exhibits opposite signs during flexion and the return movement (i.e., extension), with distinct local maxima and minima occurring during both phases. These oscillations in the first derivative may reflect the proposed passive dynamic stability mechanism. Specifically, during the main ascending and descending phases of the torque measured at the instrumented vertebral body (e.g., L1), when the adjacent movement segment acts as the dominant movement segment (*Ṫ_MB_MB+1_*), the first derivative of the torque at the stabilizing body tends towards the standing reference value, regardless of the direction of movement (Eq. 8.5.1 and 8.5.2). The standing torque derivative is used as the reference because the absolute standing torque differs among patients.

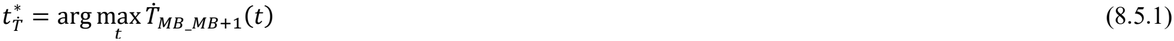

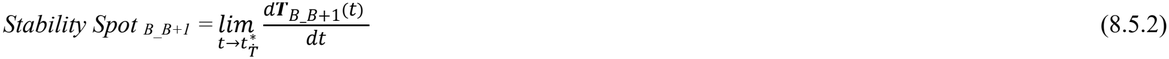

**Fig. 20.**
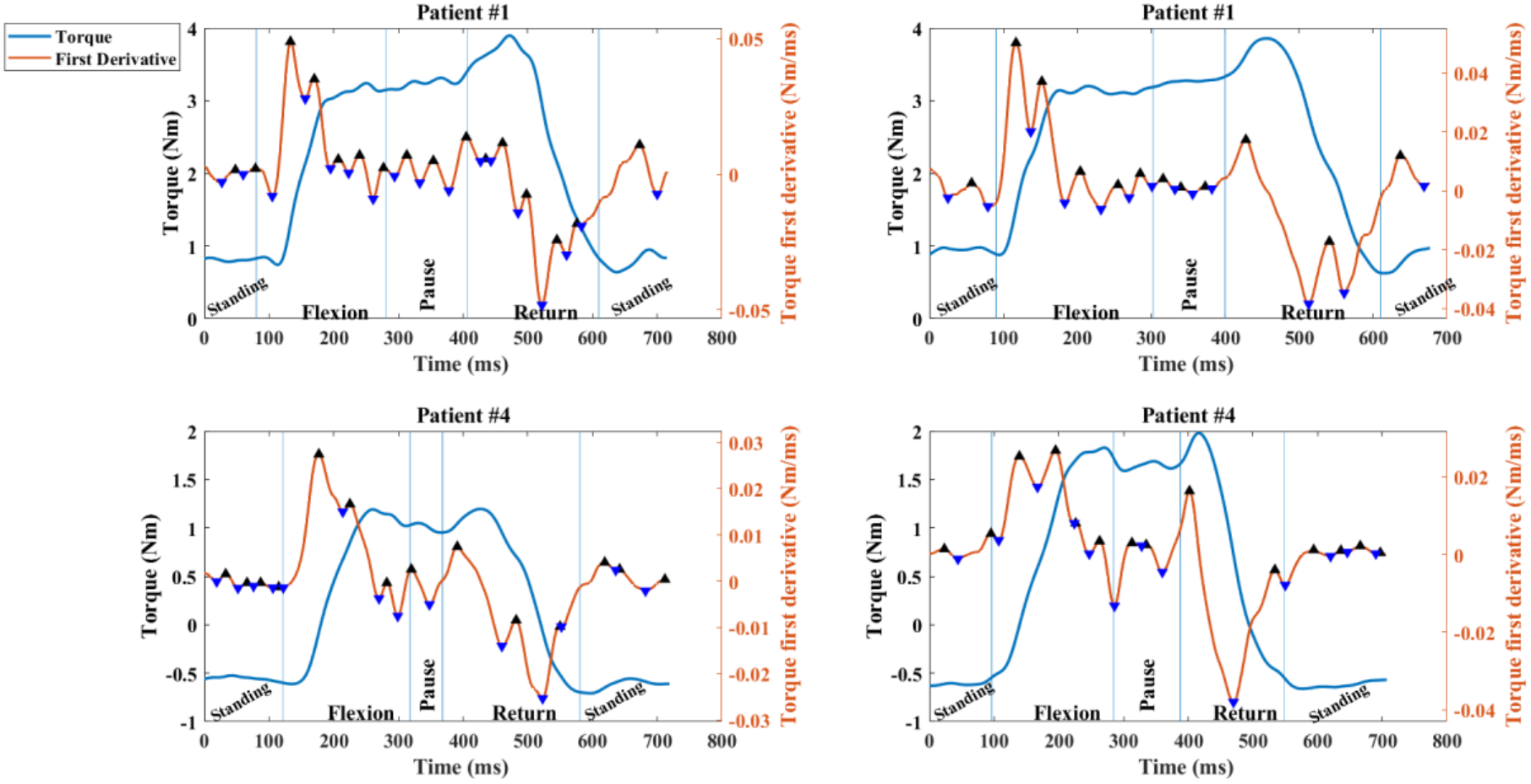
Measured torques (blue) and their first derivatives (red) from four trials in two patients (Patients #1 and #4) with L1 vertebral body replacements during standing, flexion, a pause, and the return movement. The symbols ‘^’ and ‘V’ indicate the local maxima and minima of the first derivative, respectively. According to the proposed passive dynamic stability mechanism, the local minimum (blue ‘V’) during flexion and the local maximum (black ‘^’) during the return movement correspond to the stabilizing role, particularly during the main ascending and descending phases of the L1 torque. Nm: Newton meter; ms: millisecond.

Where *Ṫ* denotes the first derivative of torque with respect to time (i.e., the rate of change of torque); *T* denotes torque; *t* represents time; *t*_*Ṫ*_^∗^ is defined as the time at which the dominant segment (MB) reaches its local maximum torque’s first derivative; *arg* denotes the argument;

## 9 Passive dynamic stability justification

### 9.1 Motor control strategies

The spinal motor control system is thought to adopt movement strategies that minimize the physiological cost of movement or maintaining a given posture [60]. For example, coordinated interactions among the cervical, thoracic, and lumbar spinal curves contribute to standing balance while reducing energy expenditure through lower muscular activity [61]. The proposed passive dynamic stability mechanism is consistent with this principle, as the extensor torques generated during flexion provide an anti-buckling function that would otherwise require additional muscle activation and its associated metabolic cost. The proposed mechanism may reduce the requirement for direct segment-by-segment neural control by allowing part of the stabilizing torque to emerge mechanically.

Further support for this concept comes from the flexion–relaxation phenomenon. During near-maximal trunk flexion, the lumbar extensor muscles become relatively electrically silent, as demonstrated by surface electromyography [62, 63]. This phenomenon is generally interpreted as a transition from the active muscular subsystem to passive structures, such as ligaments and other connective tissues, which become tensioned and generate extensor torque to counteract the gravitational flexion torque [64]. From a motor control perspective, the proposed passive dynamic stability mechanism extends this concept by suggesting that sequential movement patterns not only facilitate coordinated intervertebral motion but also reduce the need for continuous muscular torque generation, thereby lowering energy expenditure while maintaining spinal stability. The broader mechanical and physiological implications of this mechanism are discussed in the following sections.

### 9.2 Anatomical characteristics

It is widely accepted that many characteristics of the human body can be explained by their underlying anatomical structures and physiological functions. These characteristics have also evolved over time to meet functional demands and enhance human performance and adaptability [65-68]. As a flexible multibody system, the spine provides a high number of degrees of freedom, enabling mobility and flexibility while maintaining efficient physiological and biomechanical function. To better understand how the anatomical structure of the spine facilitates the proposed passive dynamic stability mechanism, it is useful to consider the return (extension) phase of trunk movement.

During the return phase, the proposed passive dynamic stability mechanism generates clockwise intervertebral torques in selected vertebral bodies that would otherwise require active muscle contraction in the absence of this mechanism. If these torques were generated solely by agonist muscles, the role of multisegmental muscles, such as the multifidus [69, 70], in providing independent segmental stability would become questionable because of the distinct mechanical interactions among adjacent vertebral bodies.

Although the multifidus has long been recognized as one of the primary active stabilizers of the lumbar spine [71], only some fascicles attach to vertebrae located two levels below their origin [70]. By contrast, the intertransversarii and interspinales muscles are anatomically well positioned to contribute to segment-specific dynamic stability. Their relatively small physiological cross-sectional areas and short fiber lengths suggest that they are better suited to increasing intervertebral stiffness and fine-tuning segmental stability than to generating substantial movement [9]. Consequently, the proposed passive dynamic stability mechanism may reduce the muscular effort required for segmental stabilization while allowing these local muscles to fulfil their primary stabilizing function rather than acting as the principal generators of movement.

Conversely, during the return phase, the lumbar flexor muscles, acting as the antagonist muscle group, are less suited to generating independent segmental torques because their anatomical architecture includes common tendinous insertions and muscle fibers that span multiple vertebral levels. This is particularly evident in the psoas major, whose upper fascicles cross several lumbar vertebral bodies and intervertebral joints. Consequently, its anatomical arrangement limits its capacity to produce distinct torques at individual lumbar motion segments.

Consistent with this interpretation, several studies have proposed that the psoas functions primarily as a dynamic stabilizer rather than as a muscle responsible for generating specific intervertebral motions, largely because there is limited evidence that it produces isolated movements at individual lumbar joints [67, 68, 72, 73]. Regardless of whether stability is provided predominantly by agonist or antagonist muscles, active muscle contraction incurs a physiological energy cost. As discussed previously, minimizing this cost is consistent with the optimization strategies adopted by the motor control system. Therefore, the proposed passive dynamic stability mechanism may provide an energetically efficient means of enhancing segmental stability while reducing the reliance on continuous muscular torque generation.

### 9.3 Passive control

Another important feature of the proposed mechanism is the proportional relationship between the action and reaction torques, whereby a larger action torque (*-T_AB_*) produces a correspondingly larger reaction (stabilizing) torque (*-T_RB_*). This proportionality provides an inherent passive control mechanism, allowing intervertebral stabilizing torques to scale automatically with the mechanical demands of movement without requiring direct neural control of every spinal segment. Reducing reliance on continuous motor control may also lessen the influence of sensorimotor impairments, which can manifest as kinematic or kinetic errors during movement. Previous studies have reported impairments in position or movement sense during standing and sitting [74], pelvic-sacral tilting [75], upright and slouched sitting postures [76], trunk flexion at 0°, 30°, and 60° [77], and trunk axial rotation at 30° right, 0°, and 30° left [78] in both asymptomatic individuals and patients. Although these findings do not directly validate the proposed mechanism, they suggest that reducing dependence on precise segment-by-segment motor control could improve the robustness of spinal stability in the presence of sensorimotor variability.

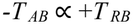

Where *-T_AB_ and +T_RB_ are* action and reaction torques, respectively.

### 9.4 Timing optimized

Under normal conditions, the motor control system requires time to receive sensory feedback from mechanoreceptors within the spinal tissues and to generate an appropriate motor response. This sensorimotor delay, commonly referred to as time delay, has been estimated to range from 44 to 78 ms for trunk muscles in healthy individuals across different movement planes [79]. Provided that the prerequisite mechanical conditions, such as an effective compressive follower load, are present, the proposed passive dynamic stability mechanism may contribute to dynamic spinal stability without relying on a time-consuming feedback loop (Eq. 9.4.1).

Biomechanical studies have also demonstrated that the motor control system is susceptible to dysfunction under conditions such as cyclic loading [80], prolonged static lumbar flexion [81], and short recovery intervals between repeated cyclic flexion tasks [82]. These observations further support the potential value of a passive mechanical stabilization mechanism that can supplement active neuromuscular control when sensorimotor performance is compromised or delayed.

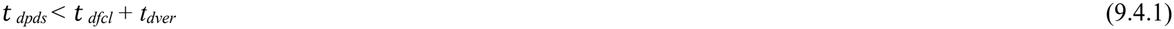

Where *t*_*dpds*_ denotes the time associated with the proposed passive dynamic stability mechanism, *t*_*dfcl*_ denotes the time required for the sensorimotor feedback–command loop, and *t*_*dver*_ denotes the time constants of viscoelastic tissue response.

### 9.5 Individual characteristics

Ageing is a well-established risk factor for low back disorders [83] and is accompanied by a progressive decline in muscle strength, neuromuscular function, and motor control, together with reductions in muscle mass associated with sarcopenia [84-87]. Under these conditions, the proposed passive dynamic stability mechanism may contribute to maintaining spinal stability during daily activities while reducing reliance on the musculoskeletal and motor control systems.

Age-related degeneration primarily affects the vertebral bodies and intervertebral discs [88, 89], thereby influencing the structural integrity of the spinal system. Nevertheless, the proposed mechanism is hypothesized to remain functional in asymptomatic individuals with low-to-moderate degenerative changes. Such degeneration may alter the temporal coordination of the mechanism, resulting in a passive stability delay in which the peak time of the first derivative for the stabilizing segment (*t*_*peak_B_B+1*_) occurs later than that of the dominant movement segment (*t*_*peak_MB_MB+1*_), Eq. (9.5.1) (Fig. 21).

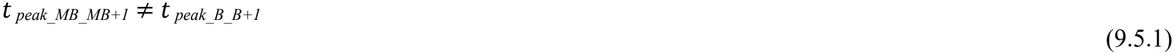

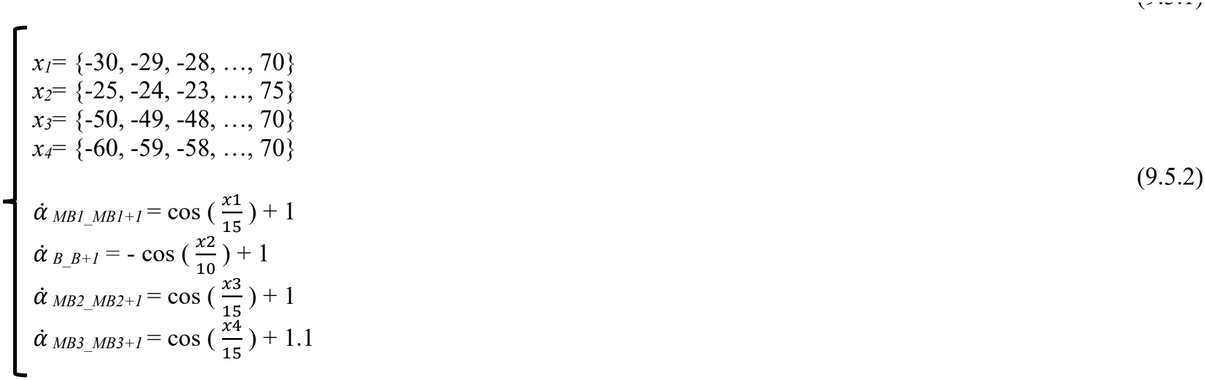

**Fig. 21.**
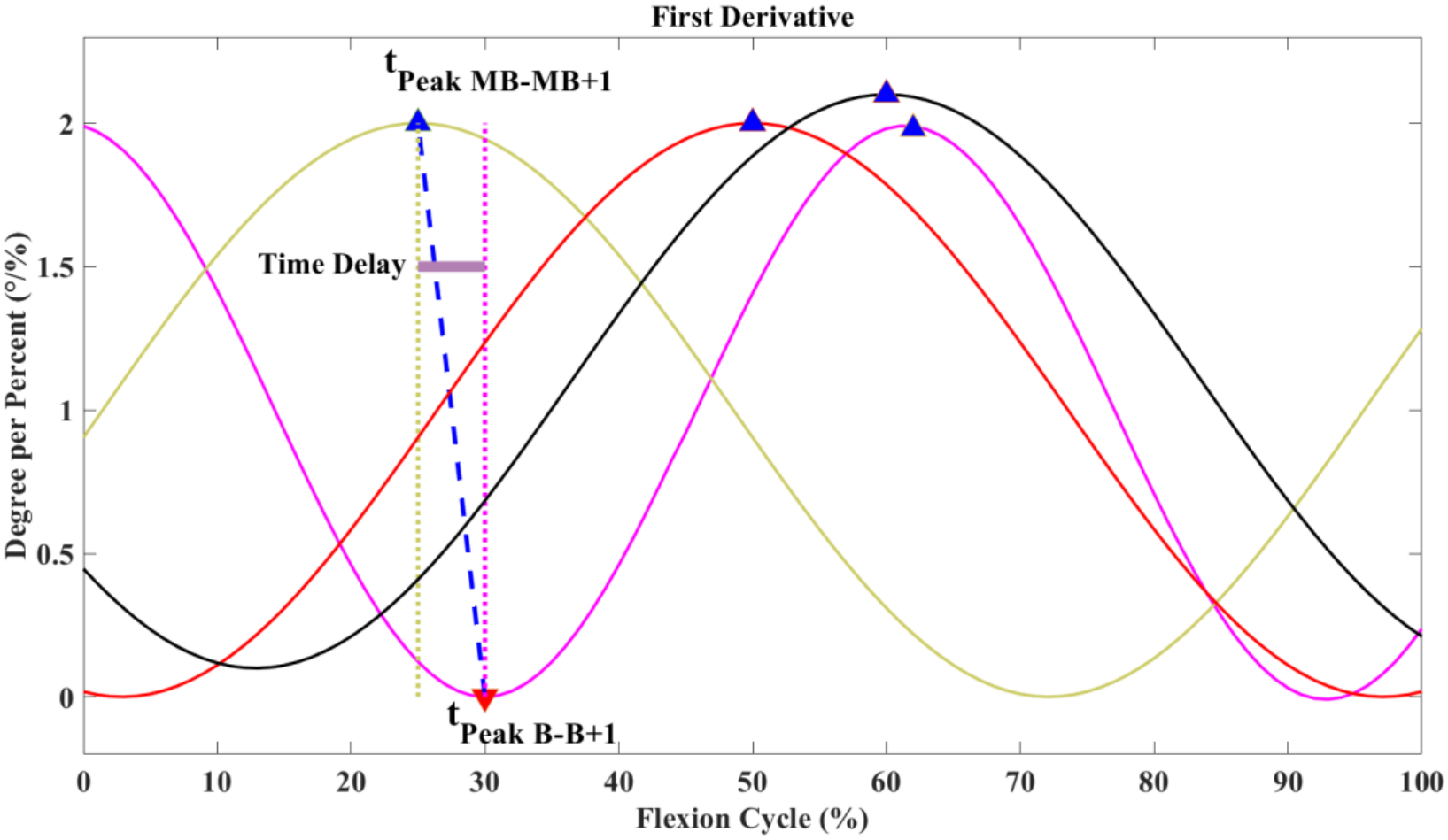
Illustration of the proposed passive stability time delay. The peak of the first derivative for the stabilising segment (magenta) occurs later than that of the dominant movement segment (mustard), indicating a temporal delay in the passive dynamic stability mechanism.

Where *x*_*1*_ represents the input to the formulation for the dominant movement body (mustard); *x*_*2*_ represents the input for the stabilizing body (magenta); *x*_*3*_ and *x*_*4*_ represent the inputs to the formulation for the non-dominant movement bodies (red and black, respectively); *α̇* represents the simulated first derivative of angular motion; *MB1, MB2, and MB3* denote the movement bodies; and *B* denotes the stabilizing body.

### 9.6 Material viscoelastic property

The viscoelastic properties of spinal tissues, including bone, intervertebral discs, ligaments, and other connective tissues, cause their mechanical response to increase with the rate of angular deformation [90], a characteristic that is well suited to the proposed passive dynamic stability mechanism. In other words, during rapid angular motion, provided that the movement pattern remains sequential, the proposed mechanism may respond more rapidly than reflex-mediated muscle activation, thereby increasing the margin of mechanical stability, even during unexpected movements such as external perturbations. Consistent with this concept, the mean latency of trunk muscle reflexes in response to perturbation has been reported to be approximately 60 ms in healthy individuals and 80 ms in patients with low back pain [79].

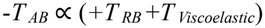

Where *-T_AB_ and +T_RB_ denote the action and reaction torques, respectively, and T_Viscoelastic_* denotes the additional torque arising from the viscoelastic response of the spinal tissues to an increased rate of angular deformation.

## 10 Limitation and recommendations for future studies

The present study proposes a conceptual framework for a hypothesized mechanism of passive mechanical stability. Its primary aim is to provide an intuitive and simplified basis for understanding the more complex experimental findings that have emerged from extensive in vivo analyses in recent years. This mechanism is hypothesized to apply exclusively to the top-down movement pattern, during which the body is driven by torque generated by the COM. The term “spot”, used in the context of stability and buckling variables, emphasizes that the proposed mechanism is applicable only to specific time points of movement, rather than to the entire range of motion. Therefore, the proposed mechanical concepts should be interpreted within this specific temporal context and should not be generalized to the entire range of motion. Accordingly, several limitations of the present study and recommendations for future research are outlined below:

The assumption of sequential motion was motivated by experimental evidence showing that more than half of asymptomatic participants exhibited this movement pattern. However, the segmental integration section also considers the possibility of simultaneous motion, indicating that sequential movement is not assumed to be universal.

In the present framework, stability and buckling are proposed as kinematics-based concepts for interpreting the temporal coordination of vertebral segment motion. Synchronous peaks in segmental angular velocities are hypothesized to represent a coordination pattern potentially relevant to buckling, whereas a segment exhibiting zero instantaneous angular velocity at a particular time is hypothesized to represent a distinct role in segmental coordination. These definitions are intended as operational hypotheses derived from observed movement patterns, rather than as established mechanical criteria for stability or buckling.

A zero instantaneous angular velocity does not necessarily indicate that a segment maintains a constant angular position, and synchronous velocity peaks do not, by themselves, demonstrate mechanical buckling. Future studies could evaluate these hypotheses using controlled perturbations, mechanical modelling, and established stability criteria to determine whether the proposed kinematic patterns correspond to measurable changes in spinal stability or susceptibility to buckling.

Under the proposed framework, an ideal stable condition is considered to occur when the angular change of segment (B_B+1) approaches zero at the time of maximum angular velocity of the dominant segment (MB), as expressed in the original formulation. Conversely, a buckling condition is hypothesized to be more likely when the angular change of segment (B_B+1) reaches its maximum value. These expressions represent preliminary kinematic hypotheses rather than established mechanical criteria. It is acknowledged that appropriate thresholds for angular change and the relevant time interval require experimental data analysis and further investigation to determine whether the proposed conditions correspond to mechanical stability or buckling.

The Stability Index has not yet been directly related to established measures of mechanical stability. Experimental observations provide preliminary evidence motivating this hypothesis. By relating segmental angular motion to specific phases of movement, the proposed approach may help clinicians interpret dynamic intervertebral behaviour. However, its clinical relevance and relationship with established stability measures remain to be determined. Further experimental validation, comparative analysis, and clinical evaluation are therefore required before its potential utility can be established.

The OpenSim comparison was designed to examine the kinematic behaviour of the model under prescribed lumbar motion, with the cervical and thoracic spine treated as rigid and the hips constrained. Because the joint kinematics were prescribed, the simulation does not independently establish passive joint torques, muscle forces, or constraint reactions. Accordingly, differences in COM velocity should be interpreted as kinematic observations rather than direct evidence of altered dynamic stability or increased buckling risk. The proposed relationship between COM motion and susceptibility to buckling remains a hypothesis that requires further investigation using dynamic and stability analyses.

The torque-derivative extrema observed in the OrthoLoad data are interpreted as preliminary experimental observations relevant to the proposed hypothesis, rather than direct evidence of stabilizing-segment mechanism. The measurements were obtained from a single instrumented vertebral body in two patients and were not accompanied by synchronized adjacent-segment kinematics or muscle activation data. Consequently, the potential contributions of spinal fusion, the implant, posture, and global trunk dynamics cannot be distinguished. Further experimental studies are required to investigate whether these observations support the proposed stabilization mechanism.

The present study focuses on spinal motion as a multibody system to develop a conceptual hypothesis regarding the relationship between sequential intersegmental movement patterns and potential stability mechanisms. Although this framework may inspire future investigations in other fields, such as robotics and exoskeleton design, its applicability to these systems has not yet been established. Further research is required to determine whether similar coordination patterns occur in other biological or engineered multibody systems and whether they contribute to dynamic stability under specific mechanical conditions.

## 11 Conclusion

This study proposes a passive dynamic intervertebral stability mechanism based on sequential movement patterns (e.g., top-down and bottom-up) and the generation of action–reaction torques between adjacent vertebral bodies. The proposed framework was developed for different movement conditions, including flexion and return (extension), and for one-, two-, and three-body integration conditions. Although conceptual, the mechanism provides a biomechanical framework for understanding how sequential intervertebral motion may contribute to spinal stability through passive mechanical interactions.

Several observations support the plausibility of the proposed mechanism. First, it is consistent with motor control strategies that seek to minimize physiological energy expenditure, providing a potential mechanical explanation for the sequential movement patterns commonly observed in healthy individuals. The proposed mechanism complements, rather than replaces, neural motor control by providing a passive mechanical contribution to intervertebral stability after movement has been initiated. Second, the anatomical organisation of the spine, comprising vertebral bodies, intervertebral discs, ligaments, and muscles with diverse material properties and joint functions, is compatible with the proposed multibody interaction mechanism. Third, the mechanism exhibits an inherent passive control property, whereby stabilising reaction torques are generated proportionally to the dominant movement torque through action–reaction interactions. Fourth, although the mechanism is assumed to operate in conjunction with other stabilising mechanisms, such as the compressive follower load, it may contribute to spinal stability without relying on the time delays associated with neural feedback and motor command generation. Fifth, because the mechanism is fundamentally mechanical rather than directly dependent on active muscle torque generation, it may remain relevant across individuals with different demographic and anthropometric characteristics and may retain functional importance even when muscle capacity is reduced, such as during ageing. Finally, the viscoelastic behaviour of spinal tissues, whereby resistance increases with the rate of loading, may further enhance the proposed mechanism during rapid movements by increasing passive intervertebral torque generation.

This mechanism is hypothesized to apply exclusively to top-down movement patterns, in which the body is driven by torque generated by the COM. Furthermore, its applicability is limited to specific time points during movement rather than the entire range of motion. Accordingly, several limitations must be acknowledged, and future research should provide independent mechanical justification for the underlying hypotheses, including the following: the definition and quantification of stability and its index; the conditions associated with buckling; the propagation of forces and torques through a linked system; bodies’ net torque; angular changes and their relevant time intervals; and the contribution of the COM to stability and buckling.

The proposed passive dynamic intervertebral stability mechanism provides a testable biomechanical hypothesis with potential implications for understanding normal spinal function, spinal disorders, and movement-related injury mechanisms. It may also inform the development of non-invasive rehabilitation strategies, biomechanical modelling approaches, and surgical planning. Future studies should evaluate the proposed mechanism experimentally and computationally in different populations, particularly older adults, occupational workers, and athletes. It may inform future investigations of robotic manipulators, humanoid robots, exoskeletons, and other articulated mechanisms exhibiting coordinated sequential motion under dynamic loading conditions.

## Acknowledgments

The authors gratefully acknowledge the developers of the OrthoLoad database (https://orthoload.com/) for making the in vivo spinal implant load measurements publicly available. The availability of these data greatly facilitated the interpretation and discussion of the proposed biomechanical framework.

## Statements and Declarations

The authors have no relevant financial or nonfinancial interests to disclose.

## Author Contributions (CRediT)

All authors contributed to conceptualization, data curation, and analysis. All authors participated in writing, reviewing, and editing the manuscript. All authors have read and approved the final version of the manuscript.

## Data Availability Statement

The corresponding author can provide the data supporting the findings of this study upon reasonable request.

## Declaration of generative AI use

No generative AI tools or AI-assisted technologies were used in the preparation of this manuscript. Therefore, no declaration is required in accordance with Elsevier’s guidelines.

## Supplementary

### S1 Step-by-step lumbar spine passive dynamic stability during flexion

In this section, the proposed passive dynamic stability mechanism is illustrated for the lumbar spine during sagittal-plane flexion with a top-down movement pattern. As discussed previously, vertebral rotation during the flexion phase is primarily driven by the gravitational torque generated by the upper body and therefore does not require positive (concentric) work from the trunk extensor muscles. Within the proposed framework, this movement can be interpreted using the sequential movement pattern and action-reaction torque transmission. The sequence progresses from L1 towards S1, and at each stage one motion segment is identified as the dominant movement segment, while the remaining segments function as either non-dominant movement segments or stabilising segments.

When the L1–L2 segment is the dominant movement segment and reaches the peak of its first derivative, the L2–L3 and L4–L5 segments can function as stabilising segments by generating passive stabilising torques, causing their angular changes to approach zero (Fig. S1.1). During the same stage, the L3–L4 and L5–S1 segments continue to rotate in the direction of movement but act as non-dominant movement segments with smaller angular changes.

**Fig. S1.1.**
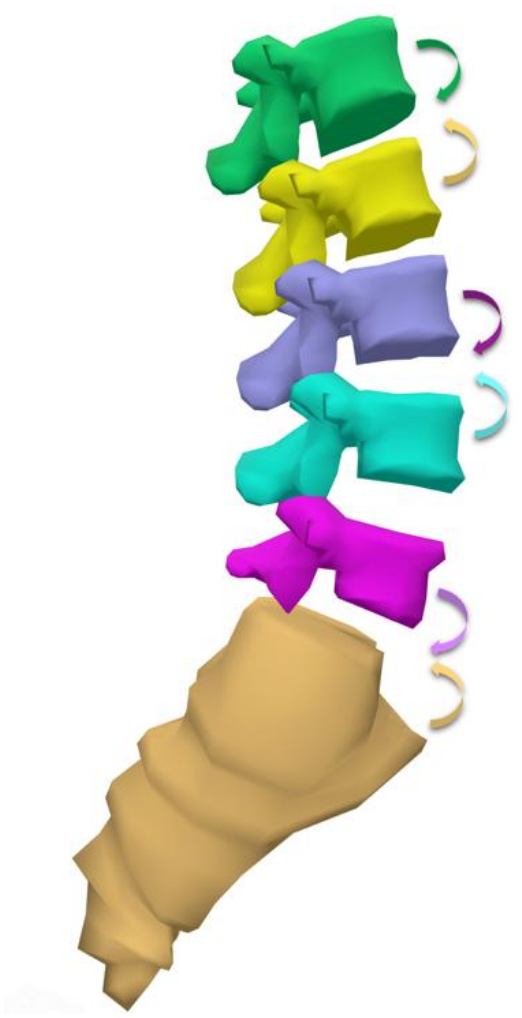
Illustration of the proposed passive dynamic stability mechanism in which the L1–L2 segment serves as the dominant movement segment. The L2–L3 and L4–L5 segments function as stabilizing segments, whereas the L3–L4 and L5–S1 segments act as non-dominant movement segments.

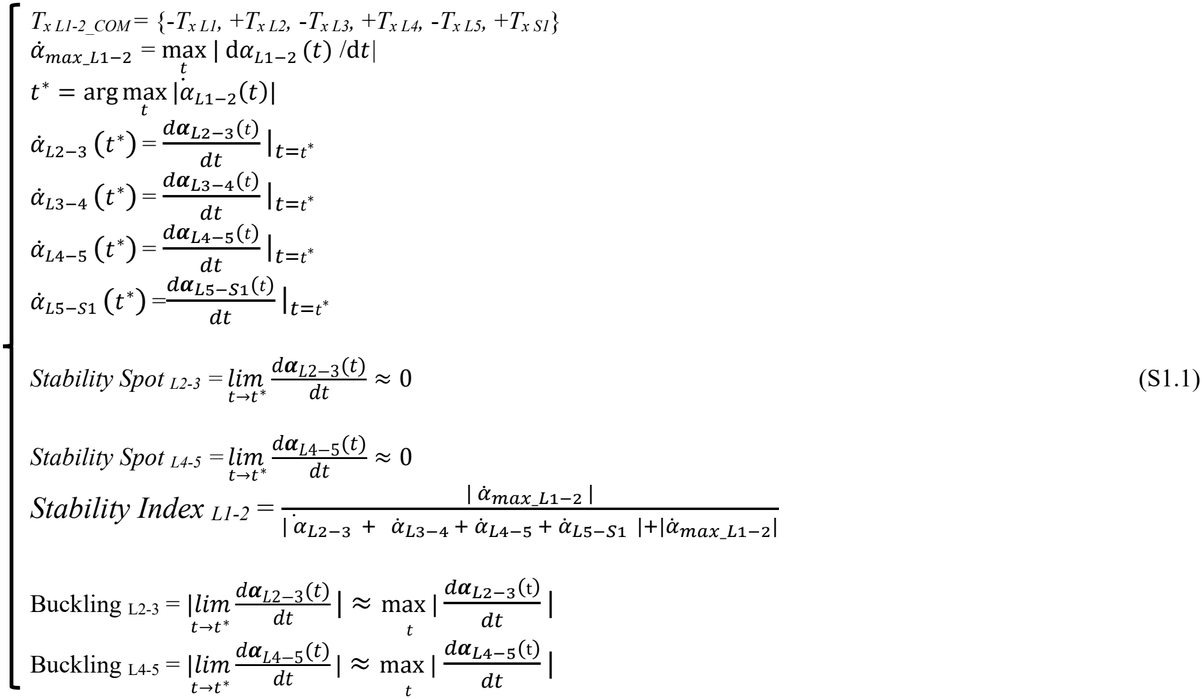

In the second stage, when the L2–L3 segment becomes the dominant movement segment and reaches the peak of its first derivative, the L1–L2, L3–L4, and L5–S1 segments function as stabilizing segments, with their angular changes tending towards zero (Fig. S1.2). During the same stage, the L4–L5 segment continues to rotate in the direction of movement but acts as the non-dominant movement segment.

**Fig. S1.2.**
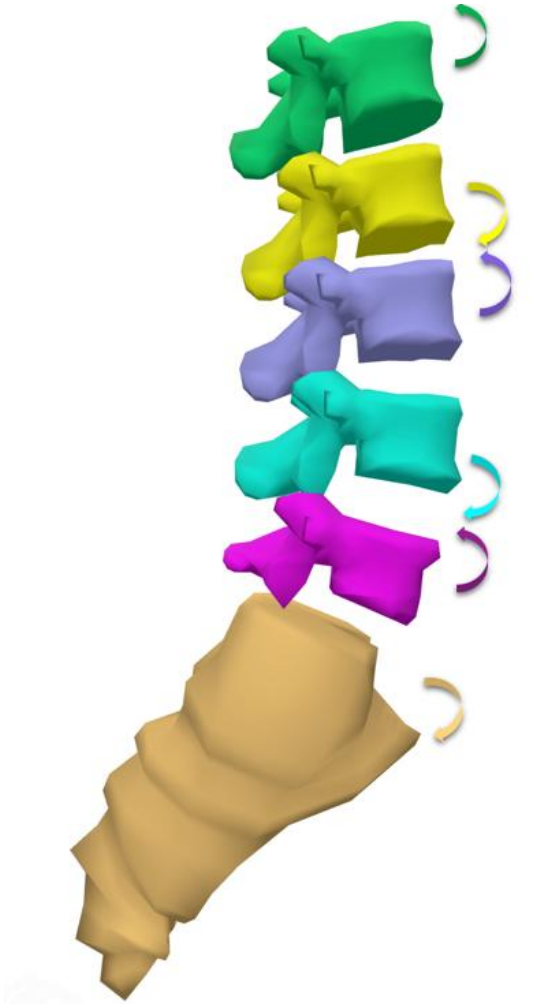
Illustration of the proposed passive dynamic stability mechanism when the L2–L3 segment acts as the dominant movement segment. The L1–L2, L3–L4, and L5–S1 segments function as stabilizing segments, whereas the L4–L5 segment acts as the non-dominant movement segment.

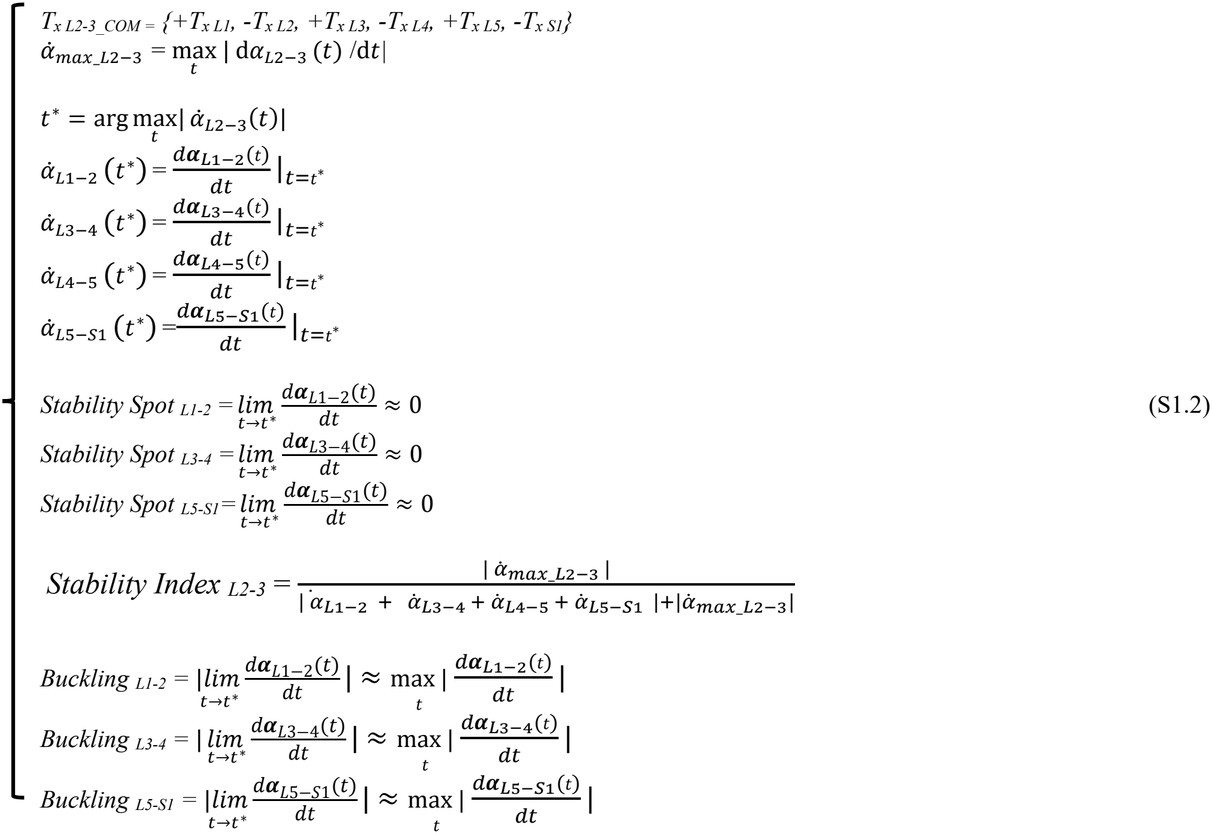

In the third stage, when the L3–L4 segment becomes the dominant movement segment and reaches the peak of its first derivative, the L2–L3 and L4–L5 segments function as stabilizing segments, with their angular changes tending towards zero (Fig. S1.3). During the same stage, the L1–L2 and L5–S1 segments continue to rotate in the direction of movement but act as non-dominant movement segments.

**Fig. S1.3.**
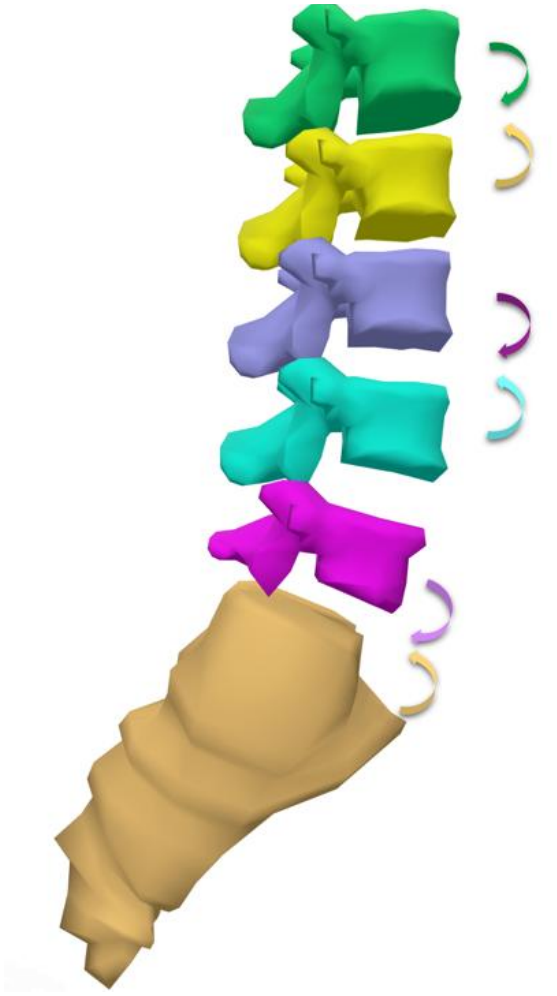
Illustration of the proposed passive dynamic stability mechanism when the L3–L4 segment acts as the dominant movement segment. The L2–L3 and L4–L5 segments function as stabilizing segments, whereas the L1–L2 and L5–S1 segments act as non-dominant movement segments.

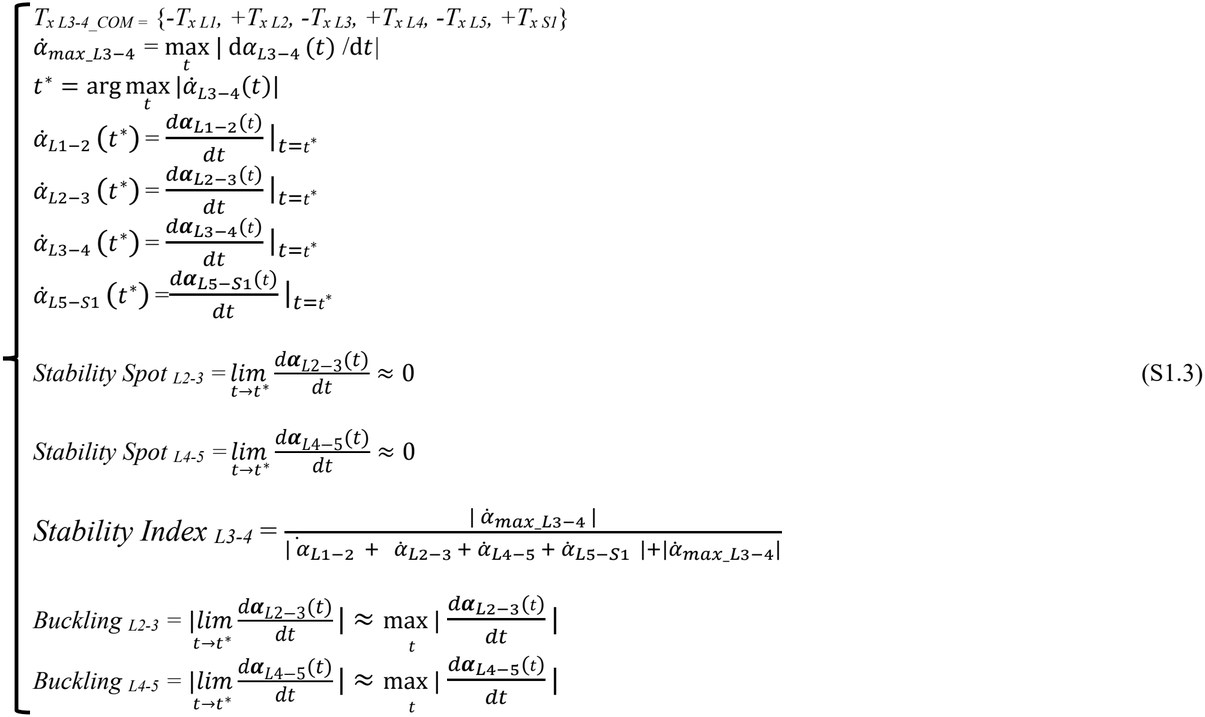

In the fourth stage, when the L4–L5 segment becomes the dominant movement segment and reaches the peak of its first derivative, the L1–L2, L3–L4, and L5–S1 segments function as stabilizing segments, with their angular changes tending towards zero (Fig. S1.4). During the same stage, the L2–L3 segment continues to rotate in the direction of movement but acts as the non-dominant movement segment.

**Fig. S1.4.**
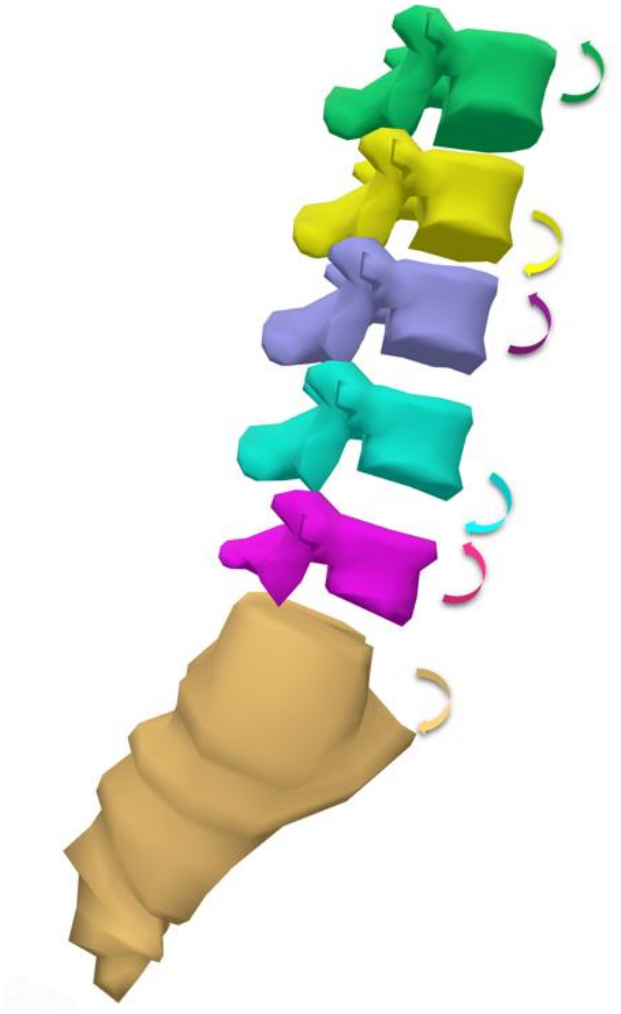
Illustration of the proposed passive dynamic stability mechanism in which the L4–L5 segment serves as the dominant movement segment. The L1–L2, L3–L4, and L5–S1 segments function as stabilizing segments, whereas the L2–L3 segment acts as the non-dominant movement segment.

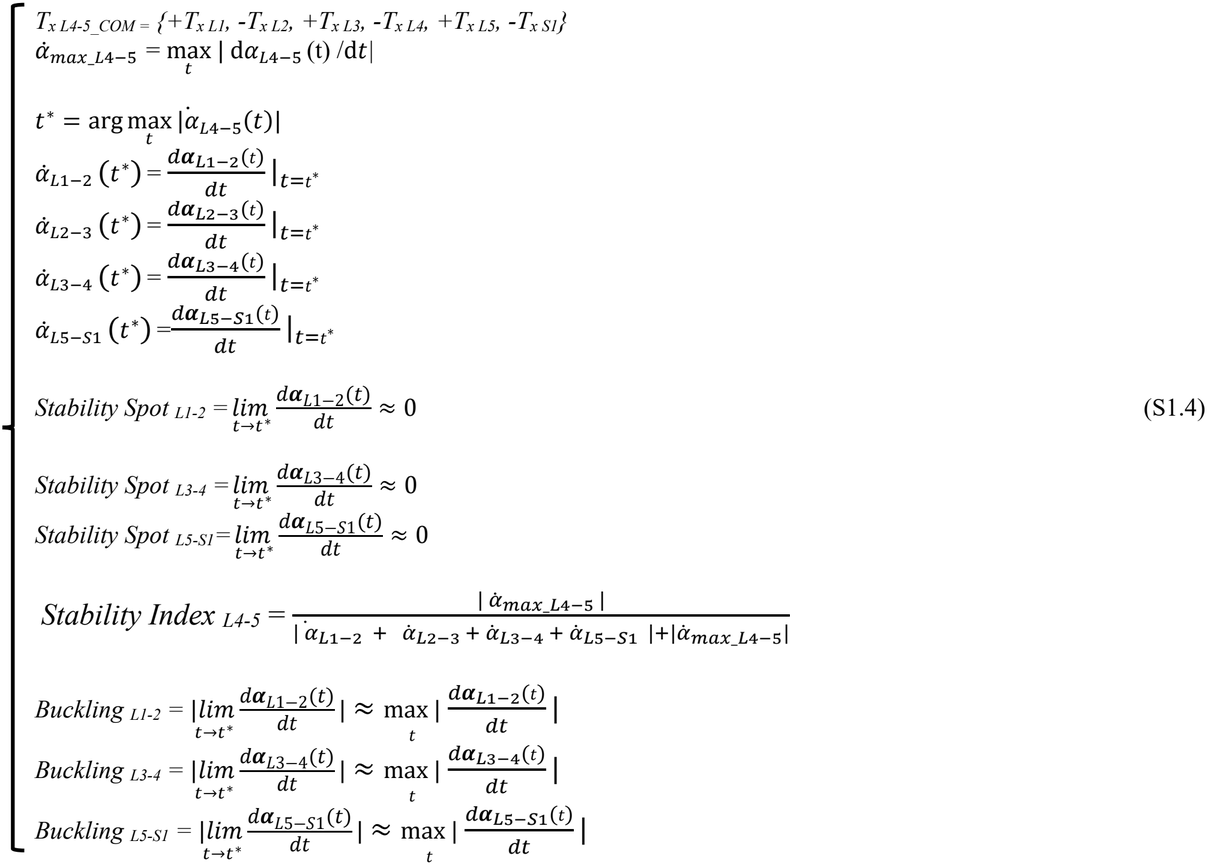

In the final stage, when the L5–S1 segment becomes the dominant movement segment and reaches the peak of its first derivative, the L2–L3 and L4–L5 segments function as stabilizing segments, with their angular changes tending towards zero (Fig. S1.5). During the same stage, the L1–L2 and L3–L4 segments continue to rotate in the direction of movement but act as non-dominant movement segments.

**Fig. S1.5.**
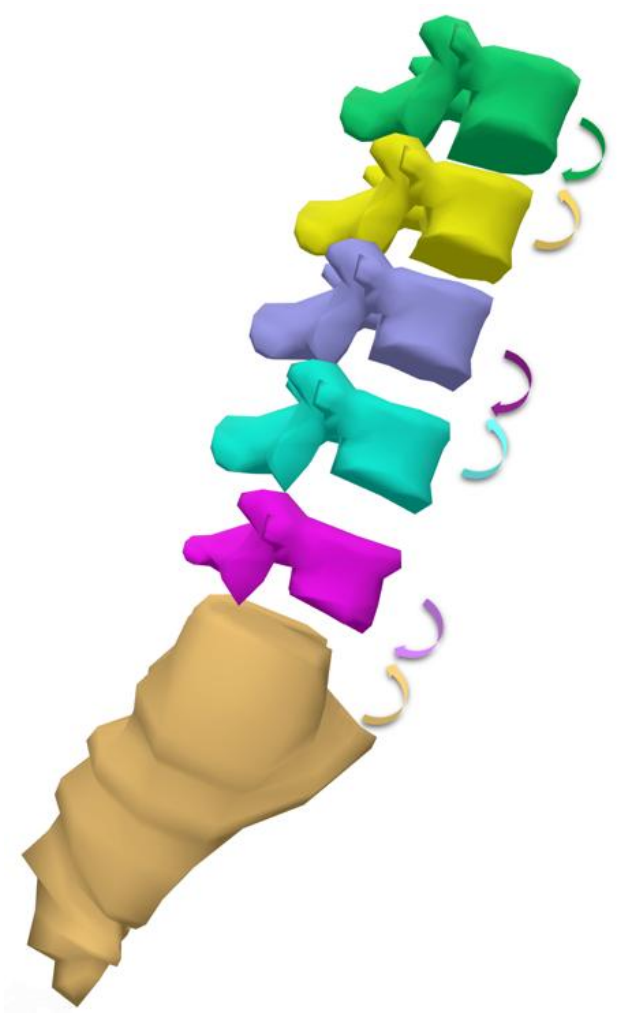
Illustration of the proposed passive dynamic stability mechanism when the L5–S1 segment acts as the dominant movement segment. The L2–L3 and L4–L5 segments function as stabilizing segments, whereas the L1–L2 and L3–L4 segments act as non-dominant movement segments.

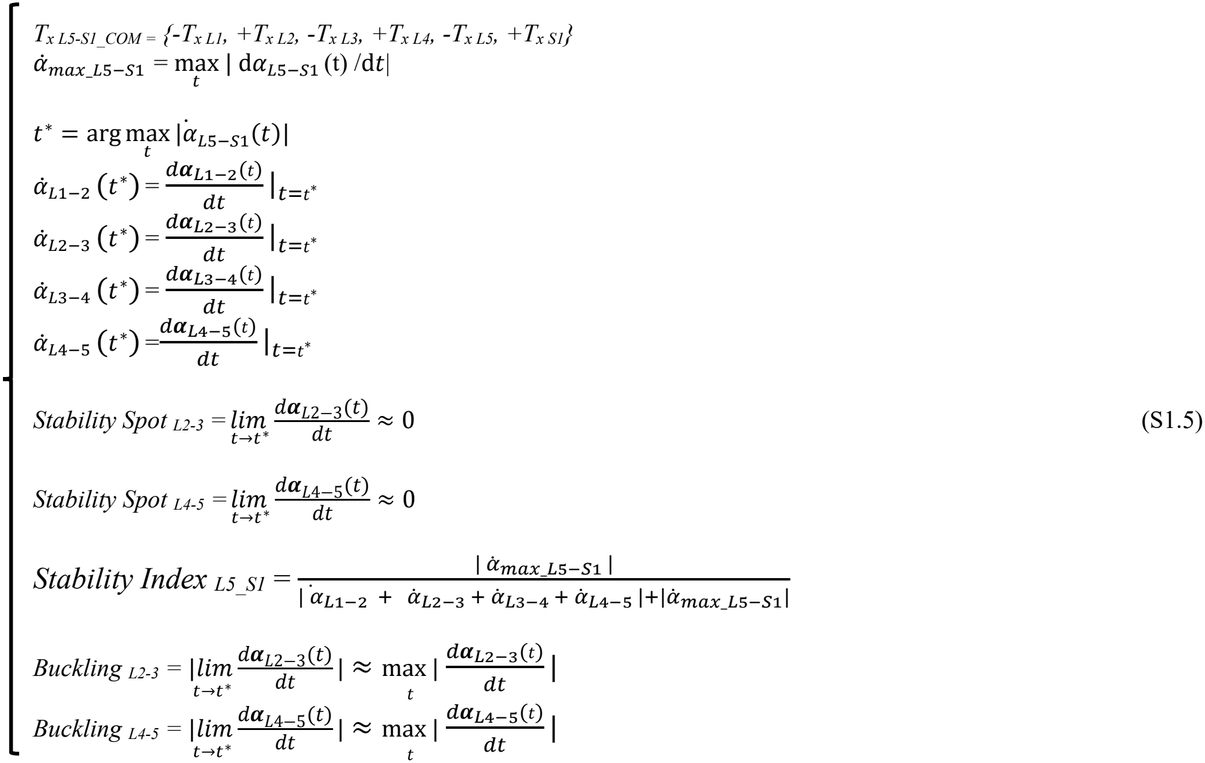

### S2 Lumbar spine passive dynamic stability during the return phase

During the return (extension) phase, it is hypothesised that part of the stabilising torque is generated passively. Although the trunk extensor muscles generate the primary torque required to extend the lumbar spine, the action–reaction interactions between adjacent vertebral bodies are proposed to generate passive flexor torques at the stabilising segments without requiring direct contraction of the muscles attached to those vertebral bodies. Thus, during the return phase, the proposed mechanism relies on active torque generation only at the dominant movement segment, while the stabilising torques arise passively through sequential intervertebral interactions.

As in the flexion phase, maintenance of spinal integrity through a compressive follower load is considered a prerequisite for this mechanism. This requirement is likely to be particularly important during flexion, although it remains necessary throughout the return movement.

The procedure for identifying the dominant movement segment and the associated vertebral bodies is identical to that described for flexion; only the directions of the intervertebral torques differ for the dominant, non-dominant, and stabilising segments. For clarity, this supplementary section illustrates only the stage in which the L5–S1 segment acts as the dominant movement segment during the return phase. The remaining stages follow the same principles as those described for flexion. In this example, the movement pattern is assumed to progress in a bottom-up sequence, as described by Eq. (S2.1).

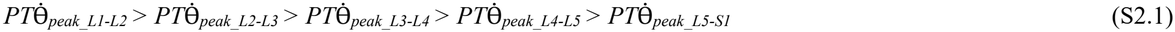

If movement is assumed to begin at the L5–S1 segment (Fig. S2), the proposed passive dynamic stability mechanism can be used to determine the interaction among adjacent vertebral bodies. At this stage, the L5–S1 segment acts as the dominant movement segment, while the L2–L3 and L4–L5 segments function as stabilizing segments, and the L1–L2 and L3–L4 segments act as non-dominant movement segments. The principal difference from the flexion phase is the source of the driving torque. During the return phase, the primary torque is generated by the trunk extensor muscles rather than by the gravitational torque of the upper body COM, whereas the action–reaction interactions among adjacent vertebral bodies are proposed to produce the passive stabilizing torques.

**Fig. S2.1.**
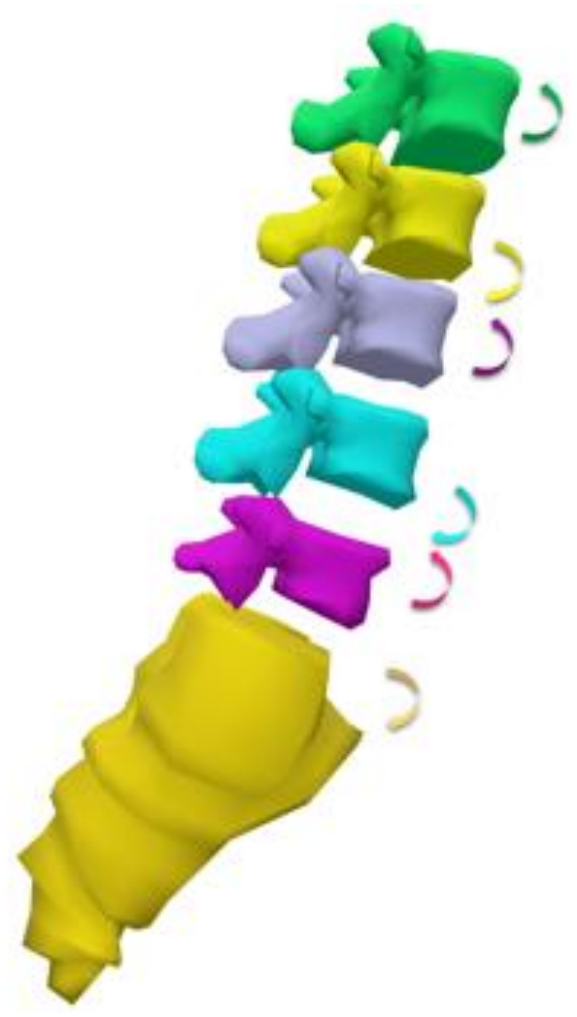
Illustration of the proposed passive dynamic stability mechanism during the return (extension) phase when the L5–S1 segment acts as the dominant movement segment. The L2–L3 and L4–L5 segments function as stabilizing segments, whereas the L1–L2 and L3–L4 segments act as non-dominant movement segments.

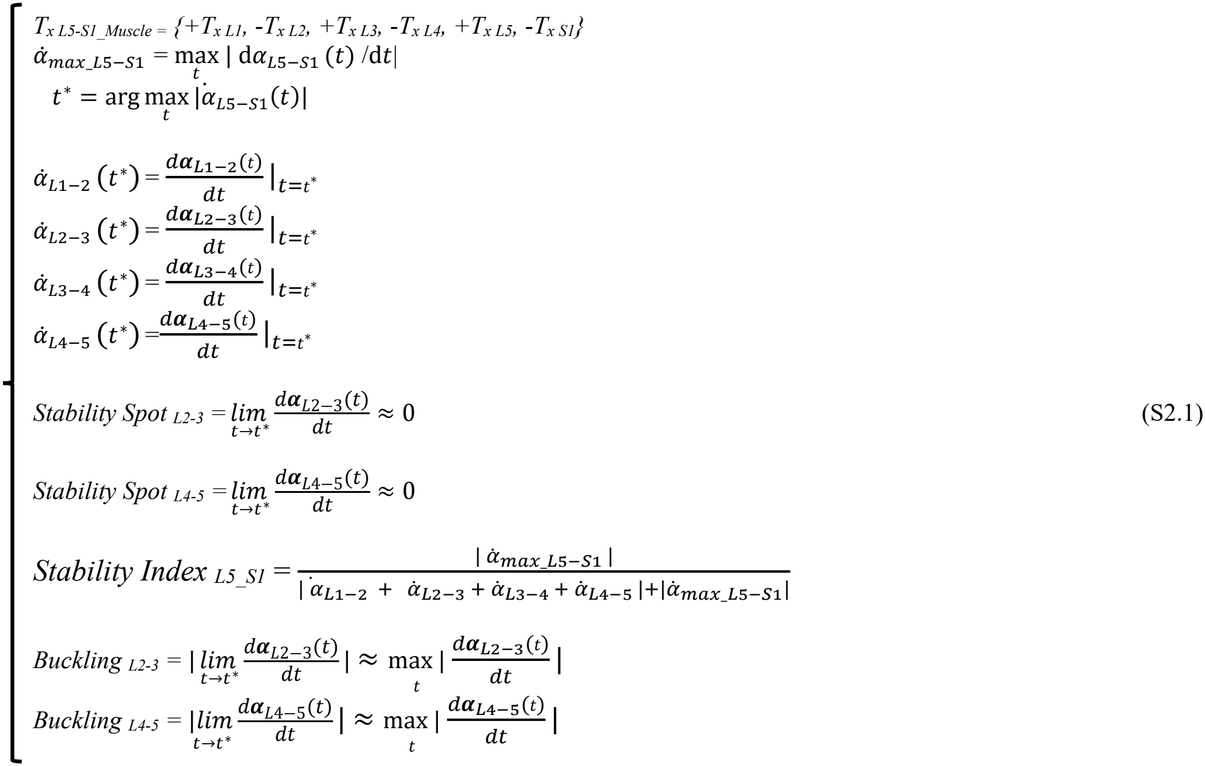

---

**Video S1.** Comparison of Sequential and Simultaneous Intervertebral Movement Patterns. The animation compares the top-down sequential and simultaneous intervertebral movement patterns using the OpenSim model. Although both movement patterns produce the same overall spinal range of motion, the simultaneous pattern generates synchronous peak angular velocities across all motion segments, resulting in a more rapid anterior displacement of the thorax center of mass (COM). In contrast, the sequential pattern propagates motion progressively along the spine, producing a smoother thorax COM trajectory. These differences illustrate the proposed mechanism by which simultaneous motion may increase the tendency for spinal buckling through perturbation-like changes in thorax COM movemen

